# Adults’ preferences for cooperation are modulated by uncertainty in joint actions

**DOI:** 10.64898/2026.12.22.776150

**Authors:** Oana Stanciu, Thomas Wolf, Gunther Knoblich, Arianna Curioni

## Abstract

People prefer to act together even when acting alone reaches the same goal with less effort. However, it is not known whether the same preference exists when acting together reduces the certainty of achieving an outcome, because joint outcomes depend on how well partners coordinate. We tested how this uncertainty affects decisions about joint action in two experiments in which dyads (N = 20 per experiment) cleared boxes on a touchscreen, either alone or by tapping in synchrony. Acting together was slower and yielded fewer points than acting alone. In Experiment 1, decision-makers chose between task modes, acting alone and acting together, while we varied the probability that boxes would yield the reward. They chose to act together on 77% of trials; this preference was above chance at all risk levels, lowest at the highest risk level, and decreased over the session. A stable bias toward acting together described most decision-makers’ choices better than learning from outcomes. In Experiment 2, the task mode (alone/together) was assigned, and decision-makers chose between a riskier, higher-expected-value and a safer lower reward distribution. Over the session, preferences over the riskier distribution increased when acting alone but not when acting together, and past rewards influenced choices less when acting together. People maintained a preference for acting together under risk, while the uncertainty of joint outcomes entered their risky choices over time.

## Introduction

Beyond their ability to coordinate, humans appear extraordinarily motivated to act together [1–3]. People cook and share meals, go for a run, or write songs together with friends whose help they do not need, and they organize much of their lives around such joint activities. Humans cooperate at a scale and with a variety unmatched by other animals, but the decision to cooperate has been explained mainly by its outcome: the benefit to the individual, to kin or to the group [1,4]. In everyday life and in the laboratory, however, instrumental benefit is often not enough to explain why people engage in cooperation while more efficient individual alternatives are available. Humans not only start to spontaneously engage in costly cooperative activities early in development [5,6], but they also prefer to achieve their goals by acting together with a partner rather than alone [7]. Recent evidence shows similar effects in adults, who choose to act together even when this is slower and costlier than acting alone [8,9], and sacrifice part of their payoff to act jointly [10].

One important limitation of these findings is that they test situations where decision makers choose cooperative action alternatives that would certainly lead to the desired outcome. In everyday life, however, people rarely act with others knowing for certain that they will achieve the desired outcome. A dinner cooked with a friend depends on their timing as much as on one’s own, and a paper written together may never be finished if a co-author loses interest. When we act with others, the outcome depends not only on our own effort, but also on how well we coordinate, on the partner’s skill, and on the partner’s commitment to the shared goal [11]. Acting together, therefore, adds sources of outcome uncertainty that are absent when acting alone [12].

Research in behavioral economics has asked the question of when and how people cooperate under risk by examining behavior in social dilemmas. In these accounts, the decision to cooperate depends on its expected material payoff, but is also shaped by social preferences, such as inequality aversion, reciprocity or guilt aversion, and beliefs about the partner. Many people are conditional cooperators, who cooperate only when they expect others to do the same [13,14]. Cooperation in these games is risky because its payoff depends on the partner’s choice. In the Stag Hunt, the cooperative option yields the highest payoff only if the partner also cooperates [15]. Mengel [16] analysed 96 prisoner’s dilemma games. In one-shot and random-rematching settings, cooperation depended mostly on risk: how much one loses by cooperating with a partner who defects. In repeated games, cooperation depended more on how much one could gain by defecting. Individual risk preferences, therefore, relate to cooperation preferences in a context-dependent way.

It is important to note that many of the costs of cooperation are behavioral rather than financial: the time and mental effort needed to coordinate, plan, and adjust to a partner who may be unreliable or unpredictable. Findings from effort-based (rather than monetary) decisions indicate that people compute effort and monetary costs differently when making decisions about others’ benefit [17]. Social foraging models also provide important insights on how people value cooperation, and describe the decision to cooperate as a trade-off between a risky cooperative option and a safer individual one. Coordinating with others can lower risk and raise the expected value of an option, but the gain has to be shared, and coordination itself has costs [18]. In these frameworks, the risk of acting together is offset by benefits that individual action cannot provide: risk dilution and collective vigilance, information about the environment gained by observing and learning from others [19,20], and future returns through reciprocity and partner choice [1,4].

Beyond the payoff structure, the source of the risk also matters. Risk is weighed more heavily when people have to trust another person’s decision [21], whereas risk from the environment can increase cooperation: in foraging contexts, cooperation becomes more likely when the environment is threatening or uncertain [18]. In joint action, where two or more agents coordinate in space and time to bring about a change in the environment [22], risk can come from yet another source. Risk is not (only) whether the partner chooses to cooperate, but how well the two partners perform together: joint action performance is often less reliable and more costly than individual performance. Imagine two friends carrying a table up a narrow staircase. Even if both intend to successfully transport the piece of furniture to the new location, they might step out of sync, lose coordination and fail to achieve their outcome. It is not straightforward for a decision maker to account for the uncertainty that joint performance may introduce, especially with a novel partner or a novel task. Because acting together can lower the chance of reaching the outcome even when both partners are fully committed to it, we ask how individuals deal with the risk of relying on joint performance to achieve individual or joint goals, and how this affects individuals’ cooperative preferences. A second open question asks whether acting together can in turn change risk preferences. That is, do people accept more or less risk when the outcome depends on joint performance than when it depends on individual performance? To test these questions, we adapted the experimental task of Curioni et al. [8], in which a decision-maker chooses to achieve an outcome alone or with a partner. Here, we introduced uncertainty about the outcome of actions. We propose that decision-makers weigh the value of each alternative, acting alone or together, by the probability of achieving the outcome, and take into account both the costs of each alternative and the perceived rewards of joint action itself. Experiment 1 tested whether the risk of failing to achieve the outcome affects the choice to act together. Participants completed a touchscreen-based game in which their goal was to tap as many boxes as possible to collect points, either alone or in synchrony with a partner, which introduced a strong coordination cost (see Figure 1). Crucially, across trials, we manipulated the proportion of faulty boxes, i.e., boxes that would not clear from the screen even if tapped correctly. Participants knew how many boxes were faulty but not which ones, so *their payoff was only certain once every box had been tapped*. As coordination makes it difficult to clear all boxes in time, choosing to complete the task with a partner means tolerating not only a lower payoff but also greater uncertainty about the outcome. A risk-averse agent seeking to maximize reward should therefore prefer to complete the task alone, and this preference should grow with the performance gap between playing alone and together.

**Figure 1.**
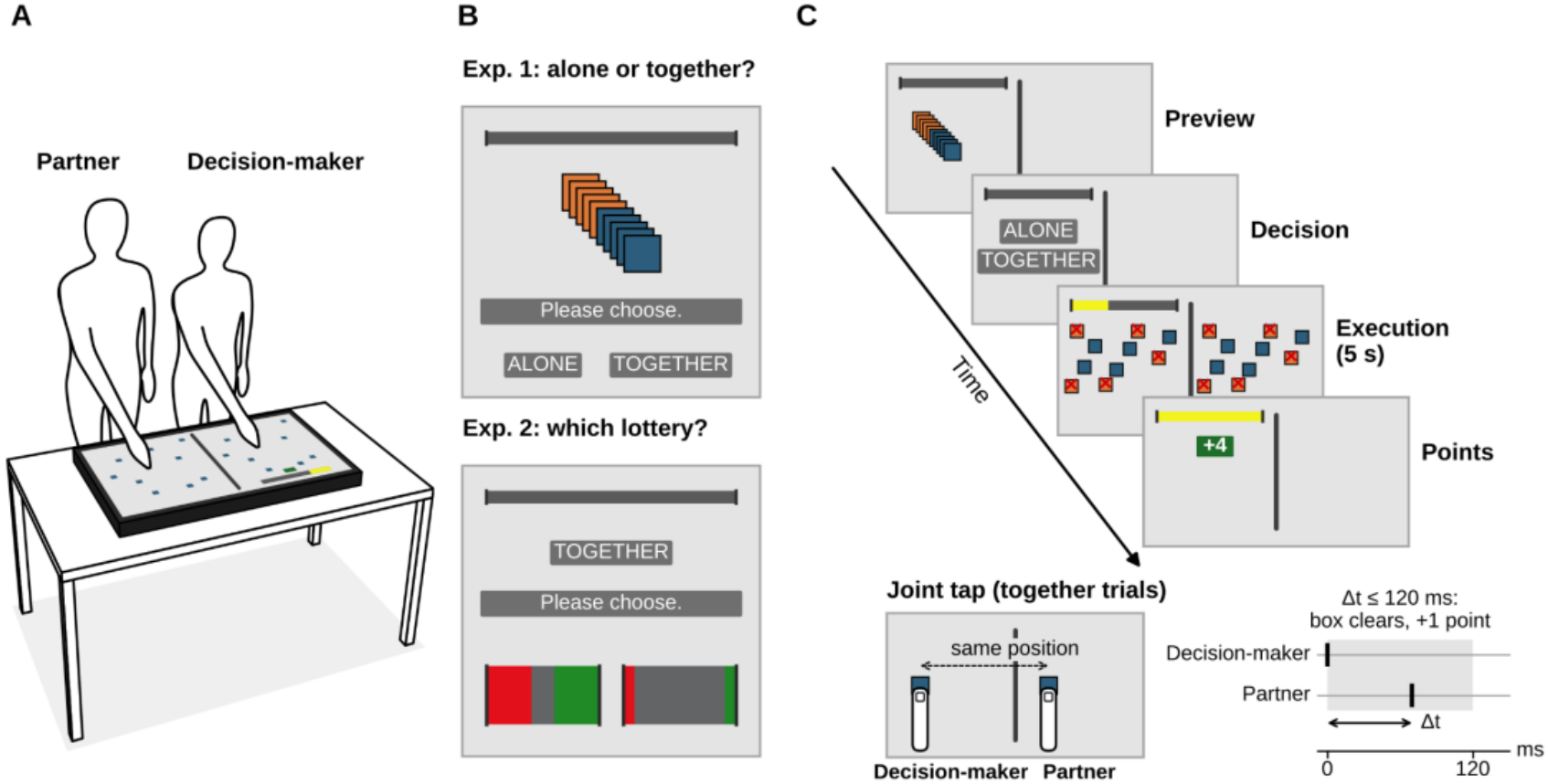
Task setup and trial structure. **(A)** The decision-maker and partner each worked on one half of a touchscreen. **(B)** Preview and choice screens on the decision-maker’s half. Experiment 1: the preview showed how many of the 10 boxes were faulty (pink; 0/10, 1/10, or 5/10), and the decision-maker then chose to act alone or together. Experiment 2: the task mode was given (alone or together) and the decision-maker chose between two distributions of points (grey: 1 point, red: 0 points, green: 3 points) previewed as coloured bars. **(C)** Trial sequence in Experiment 1: preview, decision, 5 s execution and points. Faulty boxes did not clear when tapped and were marked with a red cross. Bottom: in together trials, a box cleared only if both participants tapped it within 120 ms of each other.

Experiment 2 tested the reverse relationship: whether acting together changes how much exogenous risk people are willing to tolerate. This time, participants were told whether they would complete the box-clearing task alone or with their partner, and then chose between two sets of boxes which differed in the distribution of points. Each box was worth one of three rewards, and participants could see how many boxes of each value a set contained, but a box’s value was revealed only when it was tapped. *Clearing every box therefore guaranteed a known tota*l *value, but leaving some boxes uncleared made the total payoff uncertain*, which happened more often when playing together. By design, *one point distribution paid more on average, but its total value was less predictable when not all boxes were cleared*. Therefore, agents seeking to maximize reward should choose less-risky point distributions in trials conducted with a partner relative to trials conducted alone. Across both experiments, coordination costs made joint action both riskier and less advantageous than acting alone. In Experiment 1, this allowed us to test whether participants’ choices are best explained by a general bias to act jointly, or by adjusting their choices to the outcomes they experienced. Conversely, in Experiment 2, we tested whether the additional risks associated with joint action are factored into risky decision-making, or whether choices remain unaffected by how the action is carried out.

## Results

### Experiment 1: Acting Alone or Together?

The majority of participants (18/20) chose to complete the task *together* on more than half of the choice trials, and for 15 of them this preference was significantly above chance based on proportion z-tests (see Figure 2A). There was considerable inter-individual variability in the magnitude of the together bias, including three participants who always chose to complete the task together, but only one participant had a strong bias towards completing the task alone. On average, participants chose to complete the task together 76.88% of the time (*SD* = 24.71; *Mdn*. = 86.11; Wilcoxon signed-rank test, V = 192, *p* = .001, rank-biserial *r* = .83).

**Figure 2.**
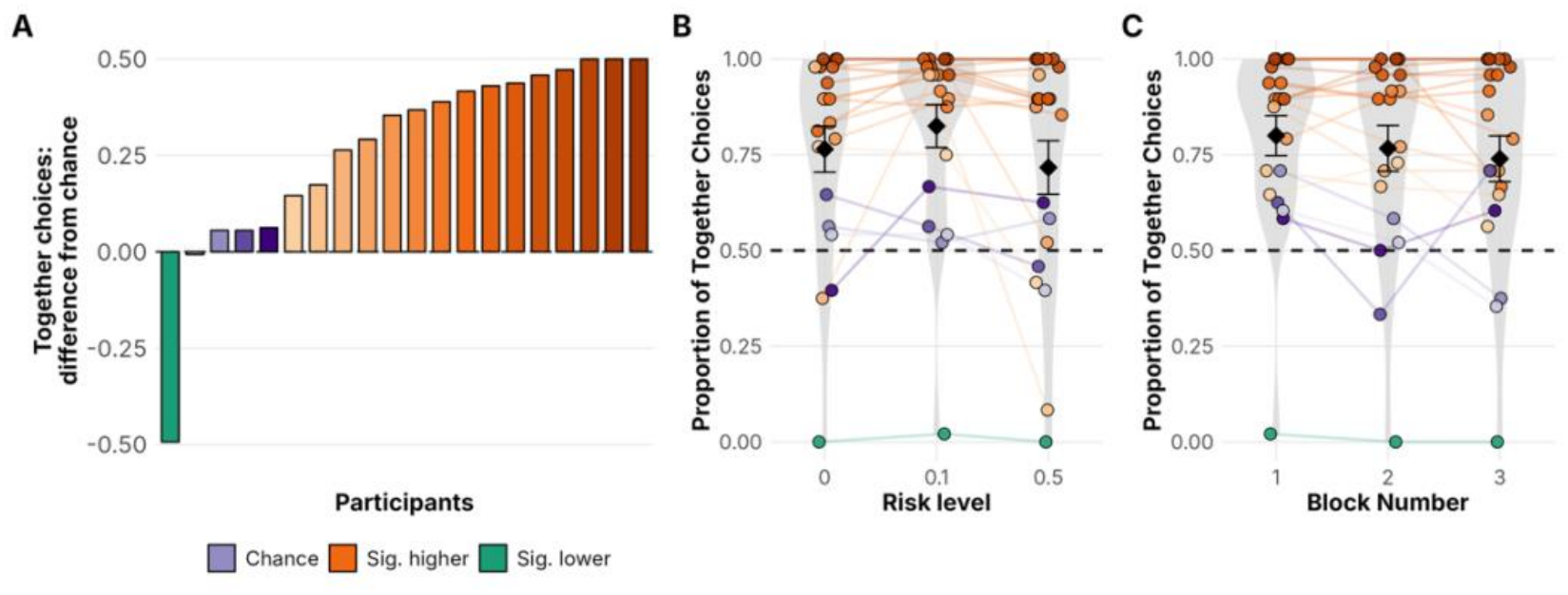
Decisions to complete the task together or alone in Experiment 1. **(A)** The task bias of each participant. Positive values indicate more together choices. Colors code differences from 50% according to proportion z-tests. **(B)** Preferences for completing the task together by manipulated risk level and **(C)** by block. (B, C) Each dot is a participant. Vertical bars denote the standard error of the mean (sem).

The risk level significantly modulated decisions in a random intercepts model, *χ*2(2) = 46.47, *p* < .001, but notably the preference for completing the task together differed significantly from chance across all risk levels (see Figure 2B and parameter estimates in Table SI C1). Participants were least likely to complete the task together under the 50% risk level (*M* = 71.67%, *SD* = 31.29, *p* = .02), followed by no risk (*M* = 76.46%, *SD* = 26.86, *p* = .006), and most likely for 10% risk (*M* = 82.50%, *SD* = 25.07, *p* = .003). When random slopes were added for risk level (dyads were allowed to differ in how risk level affected their choices), the fixed effect of risk was attenuated but remained significant, *χ*^2^(2) = 10.60, *p* = .005 (Table SI C3).

The participants’ preference for completing the task together was at odds with their performance (see Figure 3B). All participants were significantly faster at clearing a box alone (*M =* 599.29 ms, *SD =* 117.51) than together (*M =* 1045.48 ms, *SD =* 98.41*), χ*2(1) = 335.32, *p* < .001, and cleared on average more boxes alone (*M = 7*.*45, SD = 0*.*68 vs. M = 4*.*35, SD = 0*.*71), χ*2(1) = 127.43, *p* < .001 (see Figure SI B1 and Table SI C6). It is unlikely that participants were insensitive to the performance difference between alone and together trials given its magnitude and robustness across the task (see Figure 3A), as participants reached ceiling when completing the task alone. In line with objective performance, participants’ self-reports indicated that they found the task significantly more tiring (Wilcoxon’s paired test; V = 16.5, *p* = .003) and difficult (V = 2.5, *p* < .001) to complete together than alone. However, there was no significant difference in task enjoyment (V = 90, *p* = .85), and self-report ratings did not correlate significantly with choices to complete the task together (see SI F for additional results and figures). Decision-makers whose performance dropped more when acting together tended to choose to act together less often, but this relationship was not significant, *r*(18) = .31, *p* = .18 (see Figure SI B3).

**Figure 3.**
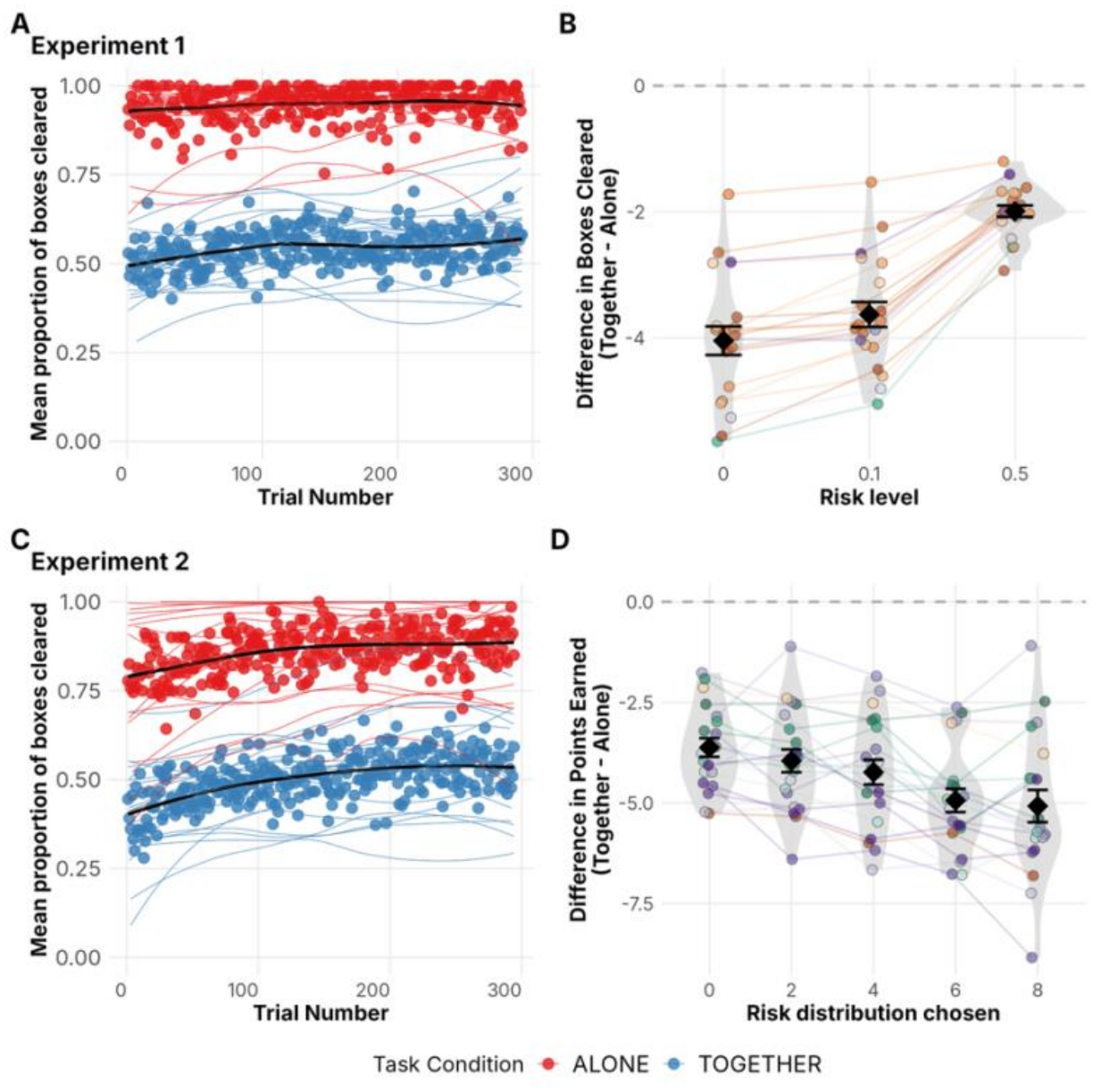
Task performance in alone and together trials in Experiment 1 (A, B) and Experiment 2 (C, D). **(A, C)** Mean proportion of boxes cleared on each trial in the alone (red) and together (blue) trials, including choice and no-choice trials. Proportion is calculated relative to the maximum number of boxes that could be cleared within each risk condition. Each dot is the average across participants for a given trial number. Thin coloured lines are LOESS fits for each participant in each condition, while thick black lines are smoothed curves (GAM). **(B)** Within-participant difference in the number of boxes cleared between together and alone trials at each risk level (Experiment 1). **(D)** Within-participant difference in the points earned in together and alone trials at each box distribution (Experiment 2). The x-axis gives the number of risky boxes (red, 0 points, and green, 3 points, in equal numbers) out of 10, from 0 (all grey, 1 point each) to 8 (2 grey, 4 red, 4 green). (B, D) Each dot is one participant’s mean difference, and faint lines connect the same participant. Participant colours match the classification in Figures 2A and 5A. Black diamonds and error bars show the group mean ± SE. The dashed line marks no difference.

There was a modest, but significant tendency to minimize the magnitude of the together bias with time, *χ*2(2) = 15.09, *p* < .001, with the percent of together choices decreasing from 80.00% (*SD* = 23.35) in the first block to 76.67% (*SD* = 26.87) in the second block, and 73.96% (*SD* = 26.82) in the final block (see Figure 2C). The odds of choosing to complete the task together were estimated to reduce by 54%, 95% CI [33%, 69%] in the last trial compared to the first trial of the task (see Table SI C3 for mixed-model estimates and Figure SI B2).

We compared models in which choices between acting alone and together reflected only a stable together bias with Q-learning models (see Figure 4 and SI E for details) in which the value of each task mode was updated from the points earned. The stable-bias model best described most decision-makers (14 of 20 by BIC), but note that individual model recovery was unreliable due to the limited number of choice trials per decision-maker and the strong, stable preference for acting together (see SI E). Hierarchical Bayesian fits showed a strong group-level bias toward collaborating (bias = 2.48, 95% CrI [1.14, 3.79]). In a model with a separate bias for each risk level (H-bias), this bias was similar at the 0% and 50% risk levels (50% − 0%: −0.35, 95% CrI [−1.19, 0.59]) and higher at the 10% level (10% − 0%: 0.66, 95% CrI [0.19, 1.21]; 50% − 10%: −1.02, 95% CrI [−1.95, −0.005]; see Figure 4). Learning rates were low (α = .036, 95% CrI [.007, .153]) and did not credibly differ between risk levels, or between outcomes of together and alone trials (H-mode; Together − Alone, logit scale: 0.72, 95% CrI [−0.59, 1.90]).

**Figure 4.**
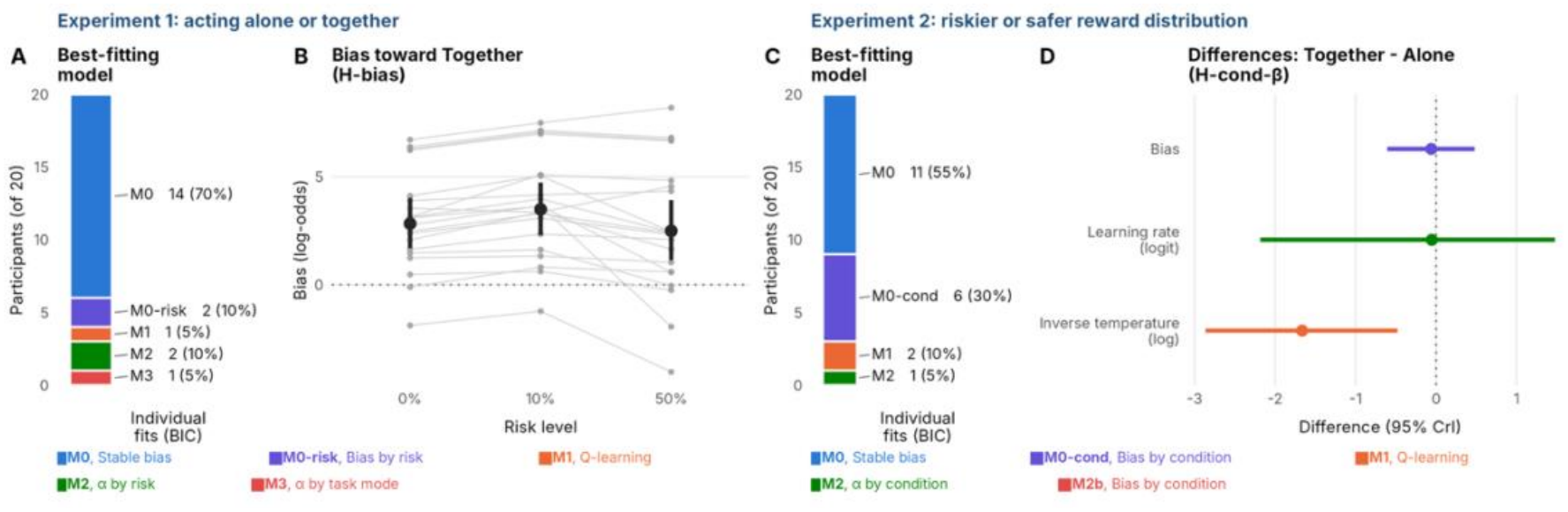
Reinforcement-Learning Model Results for Experiment 1 (A, B) and Experiment 2 (C, D). **(A, C)** Number of participants best fit by each model. **(B)** Together bias at each risk level, from the hierarchical Bayesian model with a separate bias for each risk level and a single learning rate and inverse temperature (H-bias). Large points and bars show group-level posterior medians and 95% credible intervals; small grey points connected by lines show the posterior medians of individual participants, and the dotted line marks no preference. **(D)** Group-level differences between the together and alone trials (Together − Alone; posterior medians and 95% credible intervals), from the hierarchical Bayesian model in which the bias, learning rate and inverse temperature were estimated separately for each task (H-cond-β). The bias toward the riskier distribution is shown in log-odds, the learning rate on the logit scale and the inverse temperature on the log scale.

### Experiment 2: Riskier or safer reward distribution?

In this experiment, participants chose between more or less risky point distributions. While participants were overall uncertainty-averse, this was more pronounced in the together trials than in the alone trials (see Figure 5B and random-intercept model fits in Table SI C7), *χ*2(1) = 21.19, *p* < .001. Participants chose the distribution with the higher expected points and greater risk on average in 60.69% (*SD* = 29.85) of alone trials, and 53.55% (*SD* = 29.80) of together trials. As illustrated in Figure 5A, there was considerable inter-participant variability in the together/alone differences, with many participants showing no differences. At the same time, decision-makers’ risk preferences were highly consistent across trials, *r*(18) = .75, *p* < .001 (see Figure 5B). In line with this, a random slope on task allowing the effect of acting together to differ across dyads improved the model fit, and the effect of acting together on the odds of choosing the riskier option was then no longer significant, *χ*^2^(1) = 3.09, *p* = .079 (see Table SI C9). However, task still significantly interacted with trial order (see below).

**Figure 5.**
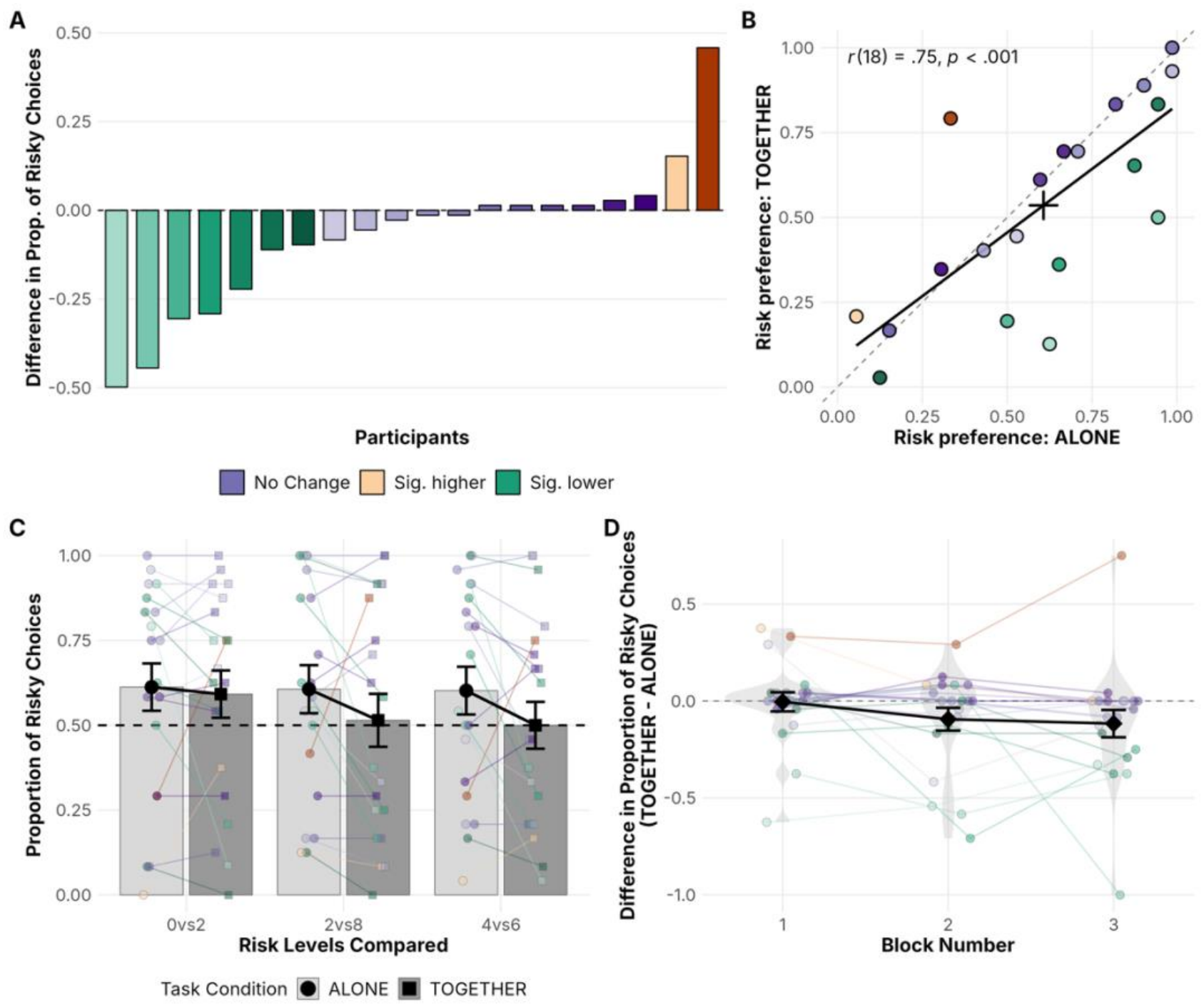
Risky choices in Experiment 2. **(A)** Difference in the proportion of risky choices between task modes (Together − Alone) for each decision-maker. Positive values indicate riskier choices in the Together task. Colours indicate whether a dyad’s difference was significant (two-proportion z-test, *p* < .05). **(B)** Risk preference in the Alone vs. Together task (points: one dyad, dashed line: equal risk-taking across task modes; solid line: least-squares regression; cross: mean). **(C)** Risky choices for each comparison of point distributions which have different risk levels. The x-axis shows the two distributions offered, given as the number of risky boxes (red, 0 points, and green, 3 points, in equal numbers) out of 10 (e.g., 2 vs. 8 = a set with 2 risky boxes vs a set with 8). Coloured lines connect each dyad’s Alone (circles) and Together (squares) values, and the black line connects task means. **(D)** Together − Alone difference in the proportion of risky choices in each of the three blocks. Coloured lines connect the same dyad across blocks, the black line connects the block means. (C, D) Black diamonds and error bars show the mean ± SE across dyads. The dashed line marks chance in C and no difference in D.

The point distribution manipulation was statistically significant, *χ*2(2) = 8.75, *p* = .013: participants chose the riskier distribution more often when it was paired with the fully certain distribution (0 vs. 2: *M* = 60.25%, *SD* = 28.75) than in the 2 vs. 8 (*M* = 56.04%, *SD* = 31.31) and 4 vs. 6 comparisons (*M* = 55.10%, *SD* = 28.73). The manipulation did not interact significantly with the trial type, *χ*2(2) = 5.51, *p* = .064. However, in exploratory contrasts, participants were estimated to be less risk-averse (and make better choices) in alone trials unless the comparison included a fully certain reward distribution (i.e., only grey boxes, see Figure 5C; alone vs. together difference in 4 vs 6 relative to 0 vs 2: *OR* = 1.64, 95% CI [1.05, 2.56], *p* = .031).

Crucially, differences in together vs. alone risk preferences emerged as the experimental session progressed (see Figure 5D, Figure SI B5 and Table SI C9), driven by an increasing propensity to make more optimal and riskier choices when performing the task alone. There was a significant interaction between trial and trial type, *χ*2(1) = 9.03, *p* = .003: from the start to the end of the experiment, the odds of choosing the riskier and higher-expected-value distribution doubled when completing the task alone (OR = 2.04, 95% CI [1.29, 3.21], *p* = .002) but did not change significantly in together trials (OR = 0.77, 95% CI [0.50, 1.20], *p* = .249).

As intended by the experimental manipulation, coordination demands translated into longer times to clear a box together (*M* = 915.33 ms, *SD* = 387.11) than alone (*M* = 528.32 ms, *SD* = 228.27, see Figure SI B4), *χ*^2^(1) = 41.26, *p* < .001, so more boxes were cleared when completing the task alone (*M* = 8.61 out of 10, *SD* = 1.84) than together (*M* = 5.01, *SD* = 1.81), *χ*^2^(1) = 63.25, *p* < .001 (see Figure 3C, Table SI C12). This difference held across all dyads (see Figure SI B4 C-D), and while performance significantly improved during the experimental session, large differences between trial types emerged from the start of the experiment (see Figure 3C; Table SI C12). In points, however, the cost of acting together grew with the risk level (χ^2^(4) = 104.53, p < .001; Figure 3D): the riskier distribution paid more in both tasks for every dyad, but its advantage was about half as large together as alone (0.75 vs. 1.47 points per trial, p < .001). Decision-makers also took longer to choose between distributions in the together than in the alone task (geometric means: 1329 vs. 1167 ms; ratio = 1.14, 95% CI [1.09, 1.19]; F(1, 19.0) = 33.75, p < .001; see SI G). Self-report measures aligned with the coordination costs, as completing the task together was again rated as more tiring (V = 28.5, *p* = .024) and difficult (V = 0, *p* < .001; see SI F). However, performance in no-choice trials (measured in points) did not correlate significantly with risky choices (alone: *r*s(18) = .38, *p* = .099; together: *r*s(18) = .15, *p* = .520; see Figure SI B6b). The decision-maker’s self-reported risky tendencies were similarly not significantly associated with taking more risky decisions in the task (*r*s(18) = .28, *p* = .240).

In individual fits, a stable bias toward the riskier distribution accounted for most decision-makers’ choices (11/20 by BIC; Figure 4). Learning from outcomes (M1) did not improve the fit for 16 of 20 decision-makers. In the hierarchical model with bias, learning rate and inverse temperature estimated separately for each task (H-cond-β), the bias varied considerably across dyads (*SD* = 1.78, 95% CrI [1.28, 2.56]) and was consistent within dyads across tasks (posterior correlation = .84, 95% CrI [.75, .91]), but did not differ between tasks (Together − Alone: −0.06, 95% CrI [−0.61, 0.48]). credibly between tasks (Alone: α = .059; Together: α = .052; logit difference: −0.06, 95% CrI [−2.19, 1.48]), but the weight of learned values on choice was lower in the together task (β = 0.39 vs. 2.09; log difference: −1.67, 95% CrI [−2.86, −0.48]; see Figure 4 and SI E).

## Discussion

Previous work has shown that humans prefer to cooperate even when the same goal can be achieved with less effort by acting alone [8]. Here, we extend these results by demonstrating that a general preference for joint action holds even when acting together is not only less advantageous in terms of cooperation costs and expected reward, but also entails greater uncertainty about the action’s outcome. Further, we show that, over time, people become more willing to take rewarding risks when acting alone but remain more cautious when acting jointly, likely to offset the greater uncertainty that joint action entails.

In Experiment 1, the expected reward when acting together was evidently lower for all dyads, and participants explicitly reported incurring higher cognitive costs when completing the task together. And yet, as in previous work [8–10], the vast majority of participants chose to complete the task together, and reinforcement learning models indicated that this largely reflected a stable bias toward joint action. This finding is consistent with proposals that working together with others carries an intrinsic reward [11]. We cannot fully rule out the possibility that decision-makers would have made different decisions in a paradigm that eliminated tendencies for prosocial responding, that is, if their partners had not been able to observe the decision-maker’s choices. This reflects an inherent trade-off between ecological validity and experimental control as the current study aimed to meaningfully capture naturalistic joint action by asking participants to complete a coordination task side by side. It is likely that decision-makers were balancing not only their own cognitive costs but also their partner’s costs [23], such as the boredom of waiting for a turn. Our interpretation is also in line with reviews of social decision-making that suggest the subjective utility of cooperating can exceed its material payoff, and that its social payoff is immediately enjoyable [24,25] (see SI F for self-report measures).

While results replicate a general stable preference for acting together vs. alone, we also find evidence that choices were rationally influenced [26] by the cognitive costs and uncertainty associated with joint action. Participants were least likely to decide to engage in joint action at the highest risk level, that is, when uncertainty about the magnitude of rewards was proportionally highest, and when completing the task together would lead to the lowest overall reward [27]. This is the first indication that decisions to act together are sensitive to the uncertainty of the outcome, at least in the absence of explicit communication. Further, the bias to complete the task together decreased significantly over time, consistent with evidence that choices based on experienced outcomes shift as those outcomes accumulate [28]. We, however, cannot attribute the shift in the together bias over time to learning effects alone, as the reinforcement model estimated low learning rates which cannot be distinguished from other gradual changes over the session, such as fatigue. More work is needed to conclusively argue that the behavioural pattern observed here is driven primarily by learning.

The mismatch between decision-makers’ choices and the costs they experienced appears irrational at first sight. Heuristics rely on what has worked in past environments rather than on computing the best option, and are rational to the degree that they fit the structure of the environment, physical or social [29]. Outside the laboratory, the benefits of acting together often outweigh coordination costs, so a stable bias toward acting together can be ecologically rational. Comparative work applies the same logic to risk: primate species that feed on more variable resources are more risk-seeking [30]. Our task reversed this structure: acting together yielded fewer points for all decision-makers and monetary rewards were not contingent on performance. In line with a bias that adjusts slowly, joint choices were least frequent at the highest risk level and decreased over the session; higher costs or longer experience may be needed to revise it.

Experiment 2 addressed a second question: whether people accept more or less risk when the outcome depends on joint rather than individual performance. We observed the same pattern of robust coordination costs, and yet, risk preferences varied considerably across dyads, while remaining consistent within individuals, suggesting that risk preference behaved like a stable disposition [31]. Reinforcement-learning models pointed to the same conclusion: choices were best captured by a stable, decision-maker-specific bias toward the riskier distribution, which varied considerably across dyads but did not differ between tasks. Importantly, with experience on the task, participants rationally increased their tolerance for risky choices when completing the task alone, but did not similarly do so when acting together, consistent with the fact that joint task performance carried greater uncertainty about the outcomes [12], and in line with our prediction that participants would choose less risky distributions when acting together. Additionally, the reduction in risky choices when acting together was absent when the comparison distribution had no risk, the only comparison in which the riskier distribution did not realistically add more risk in together rather than alone trials. These findings add a third source of risk to those that shape cooperative preferences. Previous work showed that risk that depends on a partner’s decision is weighed more heavily [21], and risk from the environment can make cooperation more likely [18]. Here, the risk arose from joint performance itself, and it influenced participants’ choices only as they gained experience with joint outcomes. An intriguing possibility, to be tested in future work, is that people tolerate a fixed overall amount of uncertainty; since relying on a partner adds social uncertainty, people may offset it by accepting less non-social risky reward distributions when acting together.

The reinforcement-learning models also raise another question for future work: whether being engaged in joint action changes not only *what* people prefer but also *how they learn* from its outcomes. Here, participants were less guided by the reward obtained when working jointly, possibly because joint outcomes were a less reliable signal of how rewarding each distribution was. Acting alongside others often provides information that acting alone cannot [19,20]. Acting jointly, however, can also introduce more sources of uncertainty, making it harder to learn from one’s own experienced outcomes. In particular, a poor joint outcome could reflect the chosen point distribution, one’s own performance, the partner’s, or their coordination, which may itself change over time, making it difficult to assign credit for the outcome [32]. In our experiment, unlike the distribution of rewards over boxes, which was described on the screen, the outcomes that could be obtained jointly were initially *ambiguous* - due to the unknown influence of joint performance - and could only be learned through experience [28]. As a result, an ambiguity attitude [33] or a greater outcome noise for joint actions could not be separated from social preferences. Future experiments could manipulate the source of uncertainty, e.g. by adding comparable uncertainty to individual performance, or its volatility, e.g. by switching partners, to isolate their influence on learning and decision-making.

There was meaningful inter-individual variability in the bias to act together (Experiment 1) and in risk profiles (Experiment 2). However, we found no significant relationship between the preference for jointly completing a task and the objective or the self-reported costs of coordination. A similar pattern of results emerged in Experiment 2, where behavioral costs were consistent with self-reported costs, but the latter was not predictive of choices. The self-reported general or financial risk preferences had positive, non-significant associations with risky choices during the experiment. We note that, across both experiments, the sample size was too small to detect small-to-mid-size effects, but the direction of the effects was consistent with predictions. Future higher-powered experiments are needed to determine whether inter-individual differences in choices are related to experienced coordination costs, personality traits, or independent behavioural measures of risk- and ambiguity-aversion.

Our findings confirm that individuals are sensitive to the risks of joint action but, at the same time, raise questions about how flexibly humans make decisions about engaging in joint action, and how they can adjust their risky choices in response to uncertainty generated by cooperation (partners). Future designs tailored to computational modelling could (e.g., Bayesian learner models) dissociate three processes. Decision-makers must infer how much additional risk acting together entails with a specific partner and task, learn the value of joint actions from these inferences, and be willing to revise their decisions accordingly, particularly when this runs counter to established social biases. In other words: do we represent not just the value of joint actions, but also their uncertainty in the same way that we represent uncertainty about our own actions? Effective collaboration likely requires more than learning which joint actions are rewarding: it requires representing, and adapting to, the uncertainty that comes from depending on a partner.

## Methods

### (i) Participants

We recruited 20 pairs for Experiment 1 (*M*_*age*_ = 24.88 ± 3.76 years; 20 female, 17 male, 3 non-binary). The random assignment resulted in 7 same-gender pairs (3 male and 4 female), 10 mixed-gender pairs, and 3 pairs including a non-binary or gender-fluid participant. Twenty-two pairs were recruited for Experiment 2, but two dyads were excluded because the experimental script stopped during the session. The final sample (*M*_*age*_ = 25.23 ± 5.05 years; 33 female and 7 male) was randomly assigned into 15 same-gender pairs (1 male and 14 female) and 5 mixed-gender pairs. Both experiments were approved by the CEU Psychological Research Ethics Board (PREBO, reference number 2021_10), and complied with the Declaration of Helsinki and later amendments. All participants signed prior informed consent and received monetary compensation independent of their task performance. The sample size was determined in G*Power 3.1 [34] to provide 80% statistical power to detect a medium effect size (d = 0.6) on binary choices using a Wilcoxon signed-rank test against a 50% chance level and an alpha of .05.

### (ii) Task

The experiments used a modified versions of the box clearing task developed by Curioni et al. [8]. On each trial, 10 boxes appeared on a touchscreen, and participants had 5 s to clear as many as possible by tapping them in any order with one finger of their dominant hand. A bar above the workspace showed the elapsed time and when it was full, the remaining boxes disappeared and the trial ended. One randomly chosen participant in each pair was the decision-maker, the other the partner. In alone trials, boxes appeared only on the decision-maker’s side, and a single tap cleared a box. In together trials, boxes appeared in matching positions on both sides, and a box cleared only if both participants tapped it within 120 ms of each other; otherwise it stayed on the screen and could be tapped again. Decision-makers scored points for the boxes cleared on their side.

Boxes were randomly positioned and looked identical until tapped, so their type (Experiment 1: broken or not; Experiment 2: point value) was revealed only by tapping. In Choice trials, the decision-maker chose between two options; in No-Choice trials, all conditions were assigned, ensuring a fixed minimum experience with every combination of task mode and risk level. Trial order was fully randomized.

#### Experiment 1

Decision-makers chose whether to act alone or together. There were 288 trials (144 Choice, 144 No-Choice), evenly split across three risk levels and, in No-Choice trials, the two task modes (i.e., alone or together). Risk was the proportion of “broken” boxes, which could not be cleared and gave no points: 0/10, 1/10 or 5/10 (0%, 10%, 50%). Boxes in the preview appeared in two colors, pink and blue, and the color pink indicated how many ‘broken’ boxes there would be in that trial. When tapped, a broken box was marked with a cross and a sound was played. Each cleared box gave 1 point, and the score was updated after every trial.

#### Experiment 2

The task was the same as in Experiment 1, except that decision-makers chose between point distributions conveying *proportions of box types* rather than between acting alone or together. Boxes were worth 1 (grey), 0 (red) or 3 points (green), and the preview showed each distribution as a coloured bar. Risk levels (0, 20, 40, 60, 80%) give the percentage of red and green boxes, which were always equal in number (see Figure 6). There were 294 trials (144 Choice, 150 No-Choice), with equal numbers of alone and together trials within each type. Choice trials were evenly split across three comparisons (0 vs. 20%, 40 vs. 60%, 20 vs. 80%). Within each comparison, one option had a higher expected value and was riskier; that is, it has greater outcome variance (see SI A). The score was displayed every fourth trial.

**Figure 6.**
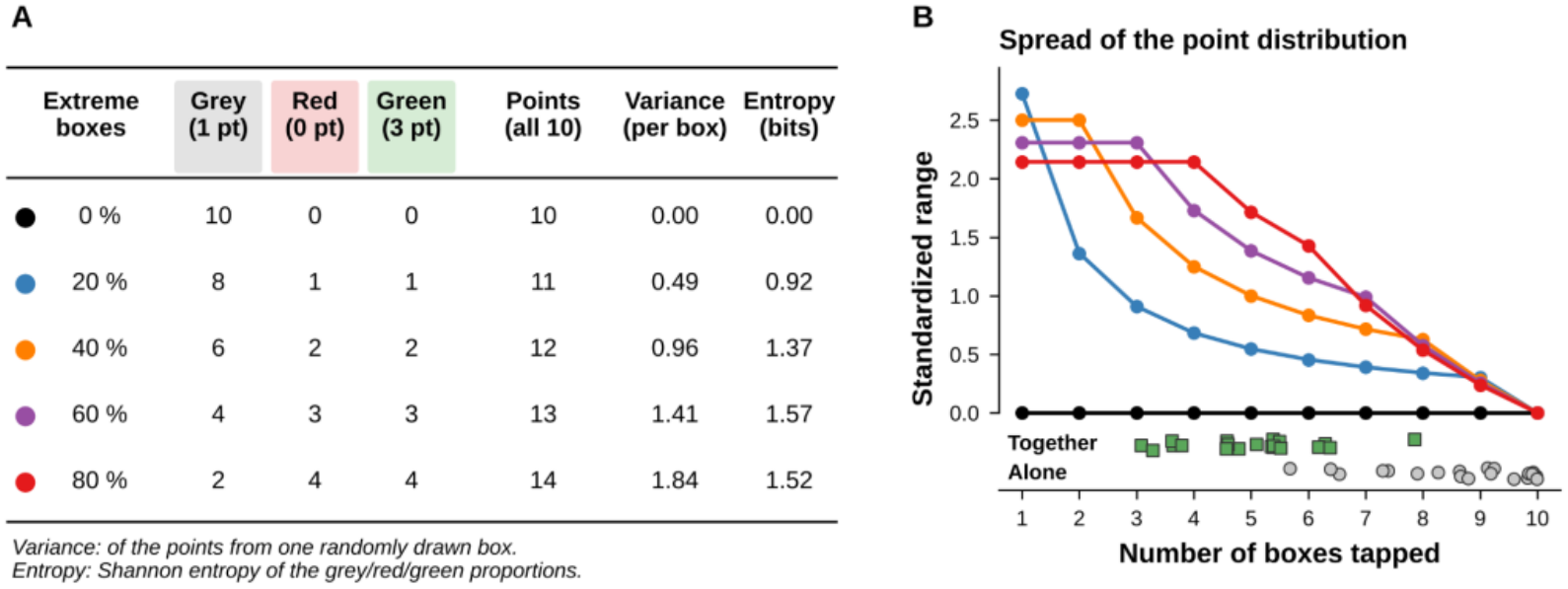
**(A)** Experiment 2 point distributions. Choice pairs: 0vs2 = 10 grey vs. 8 grey + 1 red + 1 green; 4vs6 = 6 grey + 2 red + 2 green vs. 4 grey + 3 red + 3 green; 2vs8 = 8 grey + 1 red + 1 green vs. 2 grey + 4 red + 4 green. **(B)** Spread of the attainable points as a function of the number of boxes tapped, shown as the standardized range of the point distribution: (maximum − minimum)/mean, calculated for each point distribution. Symbols show each dyad’s mean number of boxes cleared alone (grey circles; jittered vertically for visibility) and together (green squares).

### (iii) Procedure

The roles of decision-maker and partner were randomly assigned, and the decision-maker’s side of the touchscreen (left-right) was counterbalanced across pairs. Participants were instructed to look at the screen and not to communicate with each other, verbally or otherwise (see SI H for the complete instructions). Before being debriefed at the end of the experiment, which lasted approximately 1 hour, both participants completed Likert questionnaires asking about the clarity of instructions, difficulty and quality of coordination in together trials. Decision-makers additionally rated how tiring, difficult and enjoyable the two task modes were. In Experiment 2, decision-makers additionally rated their general risk preference (from avoiding to being prepared to take risks) and their willingness to take financial risks. The items used 7-point Likert scales in Experiment 1 and 10-point Likert scales in Experiment 2. See SI F for the detailed results of the self-report questionnaire.

### (iv) Apparatus and stimuli

The experiment was conducted on a 43” Iiyama PROLITE TF4338MSC-B1AG touchscreen (1920×1080 pixels resolution), divided vertically into two equal workspaces. Boxes (1.7 cm squares) were placed at random positions within a 10 × 10 grid (35.5 × 31.5 cm) on each trial, so their arrangement could not be predicted. The experimental script, trial randomization, and participants’ responses were controlled with a Max MSP patch.

## Data accessibility

The datasets and code to reproduce the analysis are available on Zenodo at https://doi.org/10.5281/zenodo.25533827.

