## Supplementary material for "Adults’ preferences for cooperation are modulated by uncertainty in joint actions": SI



| | |
|---|---|
| **Supplementary Information** | **1** |
| A. Predictions from rational decision-making | 1 |
| B. Additional figures | 4 |
| Experiment 1 | 4 |
| Experiment 2 | 6 |
| C. Mixed-effects models | 8 |
| Experiment 1 | 8 |
| Experiment 2 | 11 |
| D. Trial-by-trial analysis | 16 |
| Experiment 1 | 16 |
| Experiment 2 | 17 |
| E. Reinforcement Learning Models | 17 |
| Model recovery and parameter identifiability | 22 |
| F. Relating task performance to demographic factors and self-reports | 30 |
| Experiment 1 | 30 |
| Experiment 2 | 33 |
| G. Decision times | 36 |
| H. Instructions | 37 |
| Experiment 1 | 37 |
| Experiment 2 | 40 |



#### A. Predictions from rational decision-making

In Experiment 1, the expected difference in rewards for performing the task together vs. alone depends on the risk level, which limits the maximum number of boxes that could potentially be cleared, and on the dyad/individual’s performance (i.e., the speed of clearing a box). Given that performance when there is no risk (i.e., no boxes are broken) is close to ceiling when the task is completed alone, and in the mid-range when the task is completed together, the expected reward is always higher if the task is performed alone, and the difference is larger for the low risk levels, as this scales with the number of boxes that could be cleared.

Further, since participants do not know which boxes are rewarded, and there are potential differences in how many of the 10 boxes they can tap within the time limit, this introduces uncertainty about the expected reward if performance is below ceiling (i.e., if the participant cannot tap on all boxes within the given time limit). Therefore, uncertainty about rewards is also generally higher when the task is completed jointly. We refer to this kind of uncertainty as ambiguity, as the participant likely has only a vague estimate of their relative performance level across joint and alone trials, and learns during the task how this leads to different outcomes as a function of the risk level. Figure SI A1 below illustrates the expected value difference between the two ways of completing the task and the differences in ambiguity. General risk- and ambiguity-averse tendencies should further dissuade participants from choosing to complete the task jointly.

At the dyad level, if participants are maximizing expected value, we would expect that participants for whom the costs of joint action are greater are more likely to choose to complete the task alone in Experiment 1. Participants who are more ambiguity averse (though this was not measured here independently) should also be less likely to choose to engage in the task jointly at lower performance levels. Overall, if the experimental manipulations of the box distributions or inter-individual differences in performance do not impact choices, preferences for joint action would indicate that participants find engaging in joint action intrinsically rewarding or have a hard-wired preference for joint action in this context.

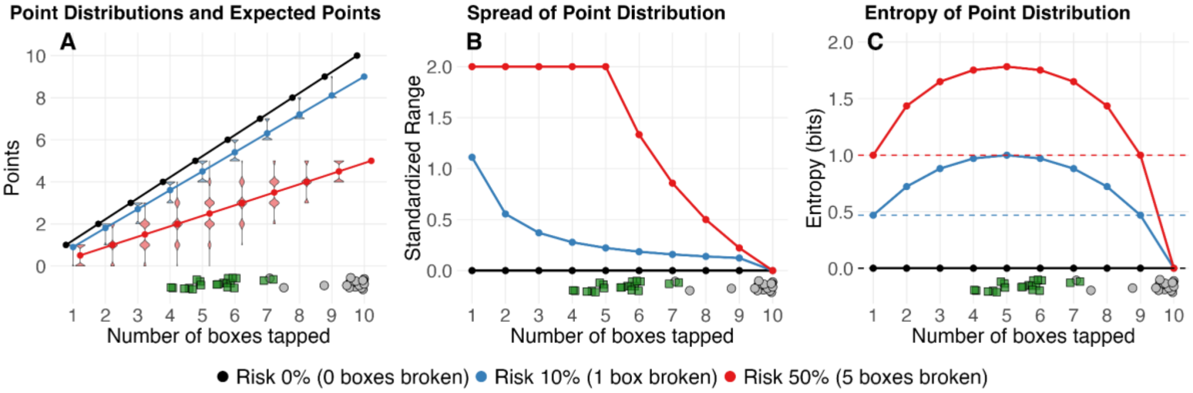


**Figure A1** Simulated Performance (Points) in Experiment 1 as a Function of Performance Level and Risk. Each trial contained 10 boxes, of which either 0 (black), 1 (blue) or 5 (red) were broken (risk levels 0%, 10% and 50%), with working boxes worth 1 point and broken boxes 0 points. The x-axis shows a hypothetical performance level, i.e., how many of the 10 boxes could be tapped in the allotted time, including any broken boxes. **(A)** Distribution of points (violins) and mean points (dots and lines) across 10,000 simulated trials per risk level, with the order of working and broken boxes randomised on each trial. Risk levels are offset horizontally for visibility. **(B)** Standardised range of the point distribution, (maximum − minimum)/mean. **(C)** Shannon entropy of the point distribution (bits). Dashed lines show the entropy of the outcome of a single box at each risk level. Values in B and C were calculated exactly from all possible sets of tapped boxes. Symbols at the bottom of each panel (vertically jittered for visibility) show the mean number of boxes tapped by each dyad ($n = 20$) in the Alone (gray circles) and Together (green squares) conditions in Experiment 1. Means are based only on no risk trials that do not have any broken boxes, in which every successfully tapped box was cleared and counted.

In Experiment 2, the boxes displayed to participants deterministically follow the selected distribution; therefore, the maximal number of points that could be won is known, and the lottery described as more “risky” *always* offers a higher reward if all boxes can be cleared. Because of the speeded nature of the task, lower performance means that not all boxes are likely to be cleared in time, and given that the reward of a specific box is not shown before clicking on it, this leads to uncertainty about the rewards (here, ambiguity) when performance is above floor and below ceiling. Of course, the expected reward remains higher for the “riskier” box distribution, but judging which distribution will result in higher rewards is more difficult when performance is intermediate but not at ceiling (e.g., in the joint task).

Importantly, the variability in the possible rewards (i.e., the types of boxes within a distribution) leads to different levels of ambiguity as a function of the number of boxes a participant can expect to clear. As in Experiment 1, performance differences between tasks (joint vs. alone) and inter-individual differences in performance would therefore lead to differences in ambiguity (see Figure SI A2).

Note that, as seen in the figures below, some of the differences in expected rewards are fairly small in absolute terms, which may lead to diminished effects, especially when participant pay is not linked to in-task rewards.

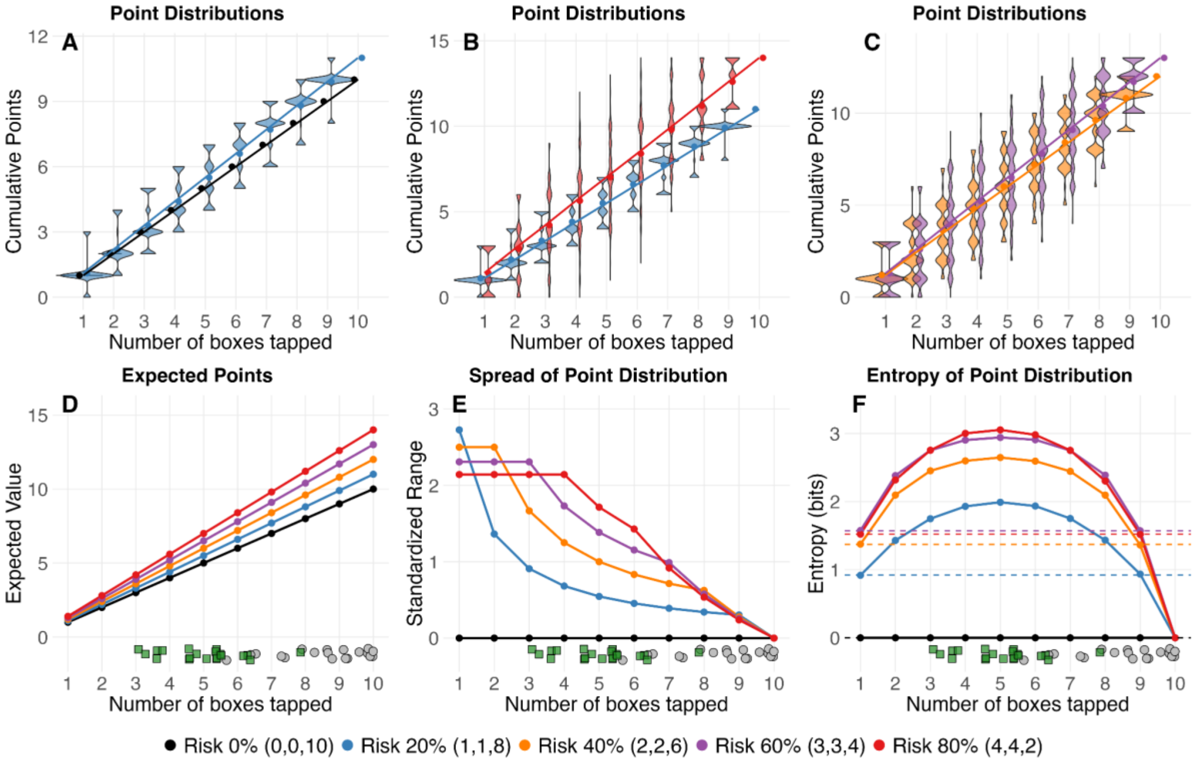


***Figure A2*** Simulated Points in Experiment 2 as a Function of Performance Level and Risk. Each trial contained 10 boxes of three types: gray boxes were worth 1 point, red boxes 0 points, and green boxes 3 points. The risk level is the percentage of boxes that were red or green (always in equal numbers); the numbers in parentheses in the legend give the number of red, green, and gray boxes, respectively. The x-axis shows the performance level, that is, how many of the 10 boxes could be tapped in the allotted time, including red boxes. Panels A–C: Distribution of cumulative points (violins) and mean points (dots and lines) across 10,000 simulated trials per risk level, with the order of the boxes randomized on each trial, for the three pairs of distributions compared in the experiment: 0% versus 20% **(A)**, 20% versus 80% **(B)**, and 40% versus 60% **(C)**. Dots and violins are offset horizontally for visibility. Panel (**D)** Expected points. Panel (**E**) Standardized range of the point distribution, (maximum − minimum)/mean. Panel (**F)** Shannon entropy of the point distribution (bits). Dashed lines show the entropy of the outcome of a single box at each risk level. Values in Panels D and E were calculated exactly; values in Panel F (jittered vertically for visibility) were estimated from the simulated trials. Symbols near the bottom of Panels D–F show the mean number of boxes tapped by each dyad (n = 20) in the Alone (gray circles) and Together (green squares) conditions in Experiment 2, based only on trials with the 0% risk distribution (all boxes gray). In the Together condition, only boxes tapped synchronously by both participants count as tapped.

### B. Additional figures

#### Experiment 1

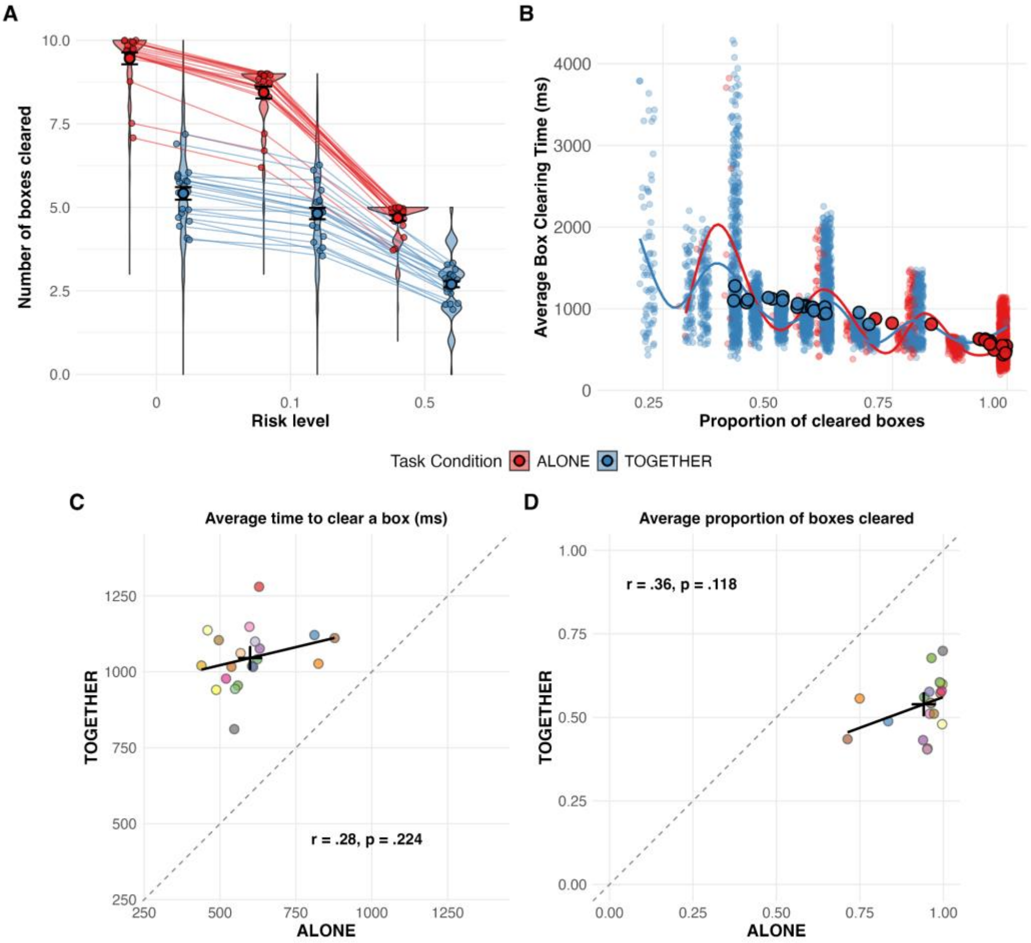



***Figure SI B1*** Task performance alone and together in Experiment 1.
**(A)** Number of boxes cleared at each risk level in alone (red) and together (blue) trials. Small dots are participant means, and lines connect a participant's means across risk levels within trial type. Large circles and error bars show the group mean ± SE. The maximum possible number of boxes was 10, 9 and 5 at risk levels 0, .1 and .5. **(B)** Average box clearing time (ms) against the proportion of boxes cleared, out of the working (non-broken) boxes on each trial. Small dots are individual trials, and large circles are participant means for each condition. Lines are smoothed fits for each condition. Trials with fewer than two cleared boxes have no clearing time and are not shown. **(C, D)** Each participant's Alone mean plotted against their Together mean for (C) average time to clear a box and (D) average proportion of boxes cleared. Each dot is one participant. The dashed identity line marks equal performance across trial types, the solid black line is the least-squares regression line, and the cross marks the mean across participants. Pearson correlations are shown in each panel. All panels include all trials, both choice and no-choice.

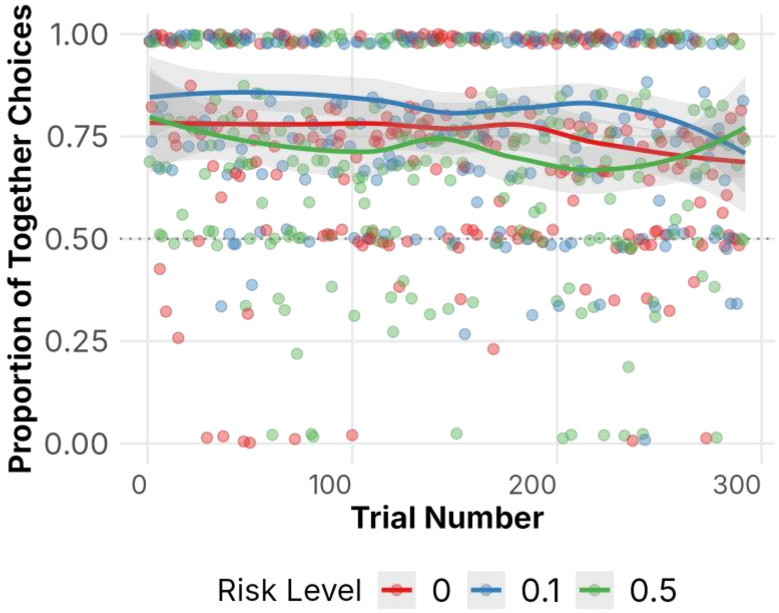


***Figure SI B2*** Effect of time on task choices in Experiment 1 by risk level.
Dots are proportion of choices across dyads at each trial number and lines represent smooth LOESS fits by risk level.

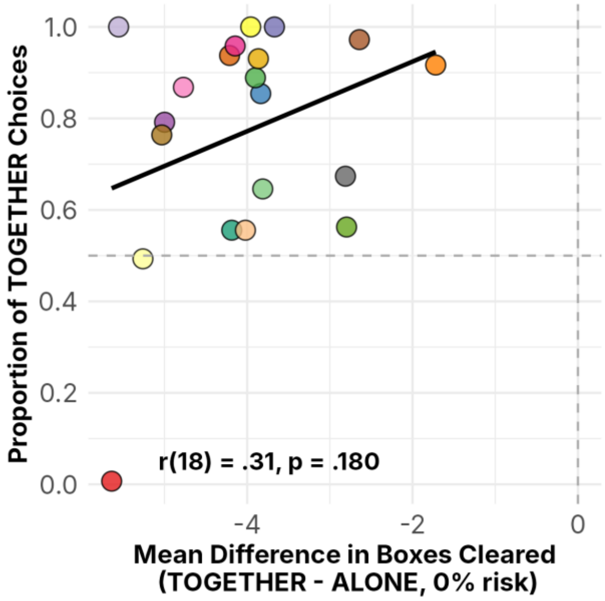


***Figure SI B3*** *Experiment 1 relationship between performance differences (mean number of boxes cleared at risk=0%) and task preferences (together vs. alone choices). Individual averages (circles) and overlaid linear fit alongside Pearson correlation.*

#### Experiment 2

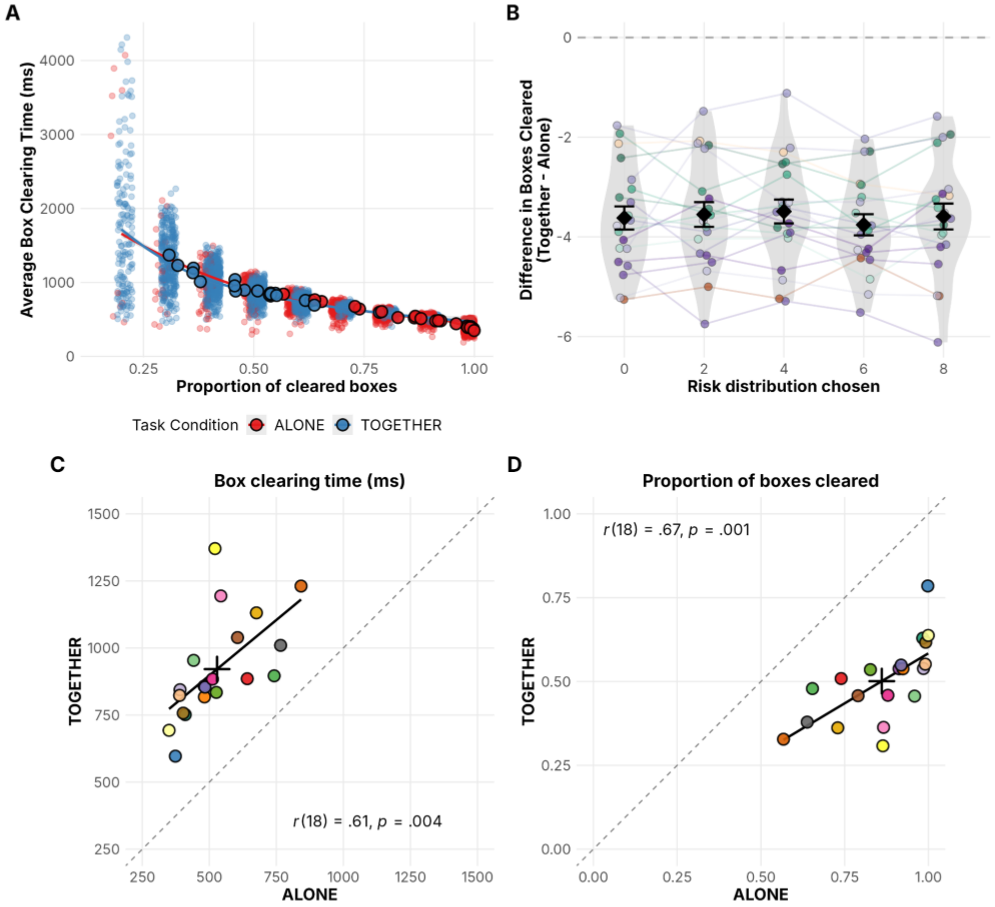



***Figure SI B4*** *Performance when completing the task alone and together in Experiment 2.*
***(A)*** *Average time to clear a box as a function of the proportion of boxes cleared in the Alone (red) and Together (blue) tasks. Small dots are individual trials (jittered horizontally), and lines are LOESS fits with 95% confidence bands for each task. Large dots are dyad means for each task. Trials with fewer than two boxes cleared (1.6%) are not shown.* ***(B)*** Within-participant difference in the number of boxes cleared between together and alone trials at each box distribution (Experiment 2). Each dot is one participant's mean difference, and faint lines connect the same participant across risk levels. Participant colours match the classification in Figure 5A. Black diamonds and error bars show the group mean ± SE. The dashed line marks no difference. *(C-D) Within-participant performance differences as measured by the average time needed to clear a box (**C)** and the average proportion of boxes cleared* (***D**). Crosses denote sample means.*

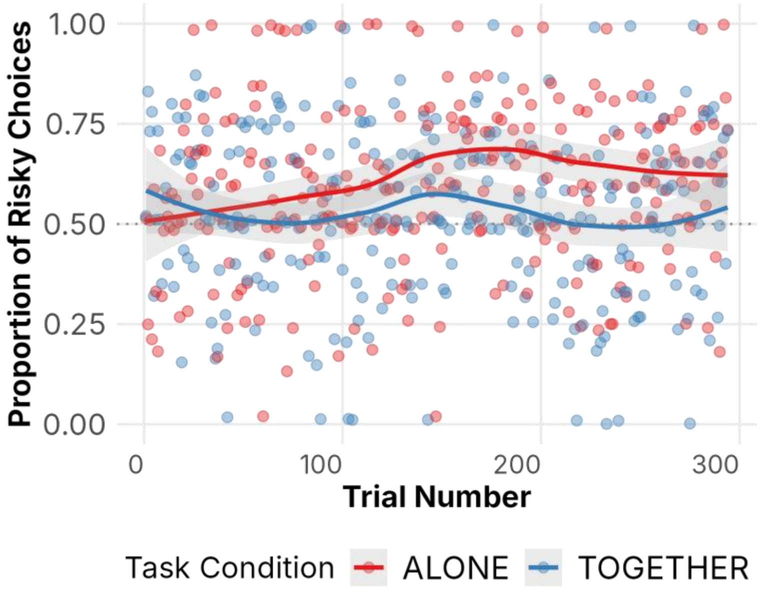


***Figure SI B5*** *Effect of time on task choices in Experiment 2.*
*Dots are proportion of choices across dyads at each trial number and lines represent smooth LOESS fits.*

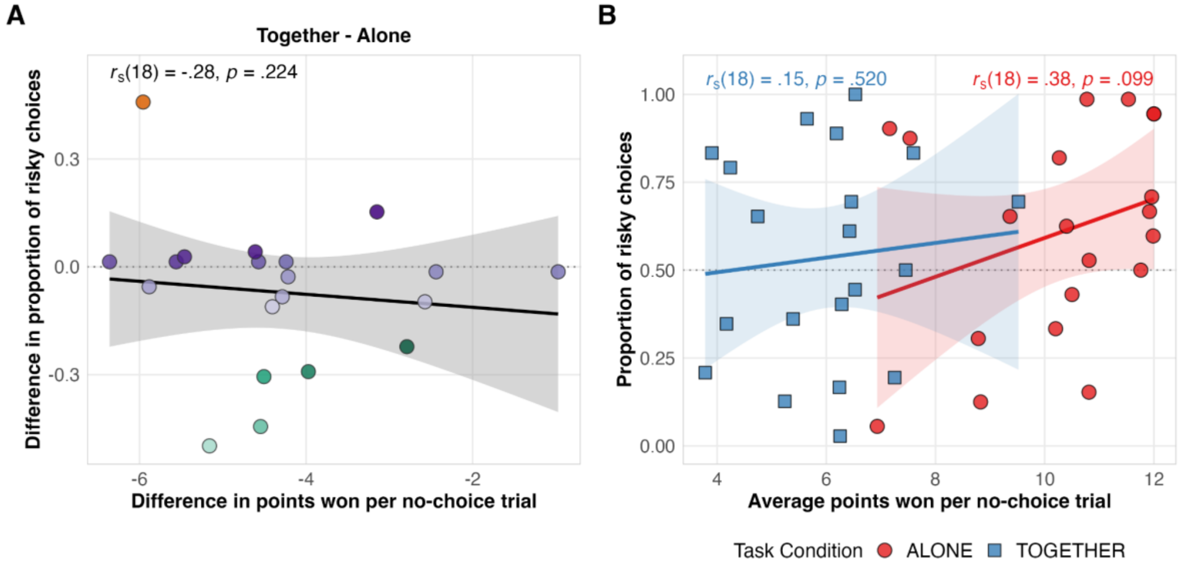


***Figure SI B6*** *Differences in risk preferences in together vs. alone trials as a function of performance differences in points in no-choice trials. Individual averages (circles) and linear fit overlaid.* ***A.*** *Differences in the points won against differences in risk preference. Color-coded according to Figure 5A: no change (purple); more risk prone when alone (green); more risk-tolerant when together (orange).* ***B.*** *Average points won and risk preferences in the two tasks.*

#### C. Mixed-effects models

During data cleaning, 173 trials (~3%) in Experiment 1 were flagged for technical errors caused by malfunctions in the Max patch that ran the task. Choices on these trials were retained, but the trials were excluded from performance measures. In Experiment 2, 3 trials were missing.

Mixed-effects logistic regressions were fitted to analyze participants’ binary choices (*Experiment 1:* alone/together choices; *Experiment 2:* less/more risky lottery choices) using the *lme4* R package (Bates et al., 2015). Random intercepts were included for participants, and the manipulated variables (*Experiment 1:* Risk level; *Experiment 2:* Task and Lottery Comparison) and their interactions were included as fixed predictors. Trial number was also included as a predictor alongside its interaction with other fixed effects. Random slopes were added for risk level (Experiment 1) and condition (Experiment 2).

In order to assess whether expected value differences (taking into account dyad performance) and ambiguity differences (measured by entropy and range of reward distributions) impacted choices, we calculated these quantities for each trial, based on a running average of the number of boxes cleared, and also added them to the mixed effects models fitting choices. Note that the expected reward and ambiguity-aversion are confounded in most trials by design: In Experiment 1, performing the task alone should lead to more points, but also less ambiguity about the number of points that will be won. In Experiment 2, distributions that offer higher expected rewards are also the ones with the more ambiguous outcomes. Further, quantitative differences between the value of different options are very small, potentially negligible in the context of a task that is not remunerated based on performance. As outlined in *SI D*, we found that participants were not sensitive to the magnitude of trial-by-trial differences in expected reward and ambiguity in a robust way.

Analogous binomial mixed models were fitted to test differences in performance (boxes cleared) as a function of the manipulated variables. Linear mixed models were used to fit the response times (RTs). Data from no-choice trials were also included in these models and are included in the reported estimates of participants’ performance. Decision times on choice trials were analysed with linear mixed models (see SI G).

Likelihood-ratio tests were used to compare nested models, and Wald $\chi^2$ tests to test overall effects.

#### Experiment 1

Tables C1–C3 present parameter estimates for mixed-effects models of the task decision (choosing Together) and were fitted on choice trials only (2,880 trials from across 20 dyads). For Tables C4–C6, the dependent variable is performance, the number of boxes cleared out of the maximum possible on each trial (i.e., the working boxes: 10, 9, or 5, as a function of risk level), and models were fitted on all trials (choice and no-choice; 5,587 trials).

**Table C1**

*Binomial Mixed-Effects Model Predicting Task Decision (Choosing Together) in Experiment 1: Risk Level, Random Intercepts*

| **Fixed effects** | **OR** | **95% CI** | ***z*** | ***p*** |
| --- | --- | --- | --- | --- |
| Intercept | 6.67 | [2.12, 23.40] | 3.36 | <.001 |
| Risk Level: .1 | 1.75 | [1.33, 2.31] | 4.01 | <.001 |
| Risk Level: .5 | 0.69 | [0.54, 0.88] | −2.94 | .003 |
| **Random effects** | **Variance** | | | |
| Participant | 5.97 | | | |

*Note.* OR = odds ratios; CI = confidence interval (profile likelihood). Reference level: Risk Level 0. Model fitted on 2,880 choice trials from 20 dyads. Overall tests (sequential Wald tests, each term after those listed before it): Risk Level, $\chi^2(2) = 46.16$, $p < .001$.

**Table C2**

*Binomial Mixed-Effects Model Predicting Task Decision (Choosing Together) in Experiment 1: Risk Level and Trial, Random Intercepts*

| **Fixed effects** | **OR** | **95% CI** | ***z*** | ***p*** |
| --- | --- | --- | --- | --- |
| Intercept | 9.47 | [2.95, 33.91] | 3.90 | <.001 |
| Risk Level: .1 | 1.76 | [1.34, 2.33] | 4.06 | <.001 |
| Risk Level: .5 | 0.69 | [0.53, 0.88] | −2.93 | .003 |
| Trial | 0.50 | [0.35, 0.73] | −3.59 | <.001 |
| **Random effects** | **Variance** | | | |
| Participant | 6.03 | | | |

*Note.* OR = odds ratios; CI = confidence interval (profile likelihood). Reference level: Risk Level 0. Model fitted on 2,880 choice trials from 20 dyads. Trial = trial number as a proportion of the experiment (0–1), so its OR is the change across the whole experiment. The Risk Level × Trial interaction was not significant and was removed, $\chi^2(2) = 0.65$, $\mathrm{p} = .721$ (likelihood-ratio test). Overall tests (sequential Wald tests, each term after those listed before it): Risk Level, $\chi^2(2) = 45.13$, $p < .001$; Trial, $\chi^2(1) = 12.81$, $p < .001$.

**Table C3**

*Binomial Mixed-Effects Model Predicting Task Decision (Choosing Together) in Experiment 1: Risk Level and Trial, Random Intercepts and Random Slopes for Risk Level*

| **Fixed effects** | **OR** | **95% CI** | ***z*** | ***p*** |
| --- | --- | --- | --- | --- |
| Intercept | 11.14 | [3.47, 35.74] | 4.05 | <.001 |
| Risk Level: .1 | 1.99 | [1.06, 3.72] | 2.15 | .031 |
| Risk Level: .5 | 0.83 | [0.29, 2.37] | −0.35 | .725 |
| Trial | 0.46 | [0.31, 0.68] | −3.90 | <.001 |
| **Random effects** | **Variance** | | | |
| Participant (intercept) | 6.23 | | | |
| Risk Level .1 (slope) | 0.96 | | | |
| Risk Level .5 (slope) | 4.52 | | | |

*Note.* OR = odds ratios; CI = confidence interval (Wald). Reference level: Risk Level 0. Trial = trial number as a proportion of the experiment (0–1), so its OR is the change across the whole experiment. Fixed effects as in Table C2. Correlations between random effects: intercept and Risk Level .1, $r = .12$; intercept and Risk Level .5, $r = -.21$; Risk Level .1 and Risk Level .5, $r = .86$. Adding the random slopes for Risk Level improved the model, $\chi^2(5) = 160.39$, $p < .001$ (likelihood-ratio test against Table C2). Overall tests: Risk Level, $\chi^2(2) = 10.60$, $p = .005$; Trial, $\chi^2(1) = 15.01$, $p < .001$.

**Table C4**

*Binomial Mixed-Effects Model Predicting Performance (Number of Boxes Cleared) in Experiment 1: Task and Risk Level, Random Intercepts*

| **Fixed effects** | **OR** | **95% CI** | ***z*** | ***p*** |
| --- | --- | --- | --- | --- |
| Intercept | 19.21 | [16.11, 22.94] | 33.92 | <.001 |
| Task: Together | 0.06 | [0.06, 0.07] | −73.04 | <.001 |
| Risk Level: .1 | 0.96 | [0.91, 1.01] | −1.75 | .080 |

| | | | | |
|---|---|---|---|---|
| Risk Level: .5 | 0.98 | [0.92, 1.04] | −0.77 | .443 |
| **Random effects** | **Variance** | | | |
| Participant | 0.12 | | | |

*Note.* OR = odds ratios; CI = confidence interval (profile likelihood). Performance = number of boxes cleared out of the maximum possible on each trial. Reference levels: Task Alone, Risk Level 0. The Task × Risk Level interaction was not significant and was removed, $\chi^2(2) = 3.92$, $p = .141$ (likelihood-ratio test). Overall tests (sequential Wald tests, each term after those listed before it): Task, $\chi^2(1) = 5337.62$, $p < .001$; Risk Level, $\chi^2(2) = 3.08$, $p = .214$.

**Table C5**

*Binomial Mixed-Effects Model Predicting Performance (Number of Boxes Cleared) in Experiment 1: Task, Risk Level and Trial, Random Intercepts*

| **Fixed effects** | **OR** | **95% CI** | ***z*** | ***p*** |
|---|---|---|---|---|
| Intercept | 16.81 | [14.03, 20.15] | 31.56 | <.001 |
| Task: Together | 0.06 | [0.06, 0.07] | −72.99 | <.001 |
| Risk Level: .1 | 0.95 | [0.91, 1.00] | −1.81 | .071 |
| Risk Level: .5 | 0.98 | [0.92, 1.04] | −0.80 | .423 |
| Trial | 1.31 | [1.21, 1.42] | 6.80 | <.001 |
| **Random effects** | **Variance** | | | |
| Participant | 0.12 | | | |

*Note.* OR = odds ratios; CI = confidence interval (profile likelihood). Performance = number of boxes cleared out of the maximum possible on each trial. Reference levels: Task Alone, Risk Level 0. Trial = trial number as a proportion of the experiment (0–1), so its OR is the change across the whole experiment. Non-significant interactions were removed one at a time, starting with the highest order (likelihood-ratio tests, in order of removal): Task × Risk Level × Trial, $\chi^2(2) = 2.41$, $p = .299$; Risk Level × Trial, $\chi^2(2) = 1.55$, $p = .461$; Task × Trial, $\chi^2(1) = 2.01$, $p = .156$; Task × Risk Level, $\chi^2(2) = 3.89$, $p = .143$. Overall tests (sequential Wald tests, each term after those listed before it): Task, $\chi^2(1) = 5323.97$, $p < .001$; Risk Level, $\chi^2(2) = 3.07$, $p = .215$; Trial, $\chi^2(1) = 46.30$, $p < .001$.

**Table C6**

*Binomial Mixed-Effects Model Predicting Performance (Number of Boxes Cleared) in Experiment 1: Task, Risk Level and Trial, Random Intercepts and Random Slopes for Task*

| **Fixed effects** | **OR** | **95% CI** | ***z*** | ***p*** |
|---|---|---|---|---|
| Intercept | 32.62 | [16.88, 63.06] | 10.37 | <.001 |
| Task: Together | 0.03 | [0.02, 0.06] | −11.25 | <.001 |
| Risk Level: .1 | 0.96 | [0.91, 1.01] | −1.75 | .080 |
| Risk Level: .5 | 0.97 | [0.91, 1.03] | −1.02 | .308 |
| Trial | 1.31 | [1.21, 1.42] | 6.77 | <.001 |
| **Random effects** | **Variance** | | | |
| Participant (intercept) | 2.14 | | | |
| Task (slope) | 1.74 | | | |

*Note.* OR = odds ratios; CI = confidence interval (Wald). Performance = number of boxes cleared out of the maximum possible on each trial. Reference levels: Task Alone, Risk Level 0. Trial = trial number as a proportion of the experiment (0–1), so its OR is the change across the whole experiment. Fixed effects as in Table C5. Correlation between random effects: intercept and Task, $r = -.98$. Adding the random slope for Task improved the model, $\chi^2(2) = 846.43$, $p < .001$ (likelihood-ratio test against Table C5). Overall tests (sequential Wald tests, each term after those listed before it): Task, $\chi^2(1) = 127.42$, $p < .001$; Risk Level, $\chi^2(2) = 3.01$, $p = .222$; Trial, $\chi^2(1) = 45.86$, $p < .001$.

#### Experiment 2

Tables C7–C9 model the choice of the riskier distribution and are fitted on choice trials only (2,879 trials from 20 dyads). Tables C10–C12 model performance, the number of boxes cleared out of the maximum possible of 10 on each trial, and are fitted on all trials (choice and no-choice; 5,877 trials).

**Table C7**

*Binomial Mixed-Effects Model Predicting Choice of the Riskier Distribution in Experiment 2: Task and Comparison, Random Intercepts*

| Fixed effects | OR | 95% CI | $z$ | $p$ |
| --- | --- | --- | --- | --- |
| Intercept | 2.04 | [0.93, 4.54] | 1.86 | .063 |
| Task: Together | 0.89 | [0.65, 1.21] | −0.76 | .449 |
| Comparison: 2 vs 8 | 0.96 | [0.71, 1.31] | −0.24 | .812 |
| Comparison: 4 vs 6 | 0.94 | [0.69, 1.28] | −0.40 | .693 |
| Task: Together × Comparison: 2 vs 8 | 0.66 | [0.43, 1.02] | −1.88 | .060 |
| Task: Together × Comparison: 4 vs 6 | 0.62 | [0.40, 0.96] | −2.15 | .032 |
| **Random effects** | **Variance** | | | |
| Participant | 2.68 | | | |

*Note.* OR = odds ratios; CI = confidence interval (profile likelihood). Outcome = choosing the riskier distribution. Reference levels: Task Alone, Comparison 0 vs 2. Because the model contains interactions, each main-effect row is the effect at the reference level of the other predictors (Task Alone, Comparison 0 vs 2). Overall tests (sequential Wald tests, each term after those listed before it): Task, $\chi^2(1) = 21.20$, $p < .001$; Comparison, $\chi^2(2) = 8.40$, $p = .015$; Task × Comparison, $\chi^2(2) = 5.48$, $p = .065$.

**Table C8**

*Binomial Mixed-Effects Model Predicting Choice of the Riskier Distribution in Experiment 2: Task, Comparison and Trial, Random Intercepts*

| Fixed effects | OR | 95% CI | $z$ | $p$ |
| --- | --- | --- | --- | --- |
| Intercept | 1.72 | [0.77, 3.89] | 1.37 | .171 |
| Task: Together | 1.03 | [0.72, 1.47] | 0.16 | .870 |
| Comparison: 2 vs 8 | 0.78 | [0.63, 0.97] | −2.25 | .024 |
| Comparison: 4 vs 6 | 0.74 | [0.59, 0.92] | −2.74 | .006 |

| | | | | |
|---|---|---|---|---|
| Trial | 1.93 | [1.24, 3.00] | 2.94 | .003 |
| Task: Together × Trial | 0.41 | [0.22, 0.75] | −2.88 | .004 |
| **Random effects** | **Variance** | | | |
| Participant | 2.69 | | | |

*Note.* OR = odds ratios; CI = confidence interval (profile likelihood). Outcome = choosing the riskier distribution. Reference levels: Task Alone, Comparison 0 vs 2. Trial = trial number as a proportion of the experiment (0–1), so its OR is the change across the whole experiment. Non-significant interactions were removed one at a time, starting with the highest order (likelihood-ratio tests, in order of removal): Task × Comparison × Trial, $\chi^2(2) = 0.24$, $p = .886$; Task × Comparison, $\chi^2(2) = 5.30$, $p = .071$; Comparison × Trial, $\chi^2(2) = 5.69$, $p = .058$. Because the model contains interactions, each main-effect row is the effect at the reference level of the other predictors (Task Alone, Comparison 0 vs 2) and at the start of the experiment (Trial = 0). Overall tests (sequential Wald tests, each term after those listed before it): Task, $\chi^2(1) = 20.70$, $p < .001$; Comparison, $\chi^2(2) = 8.37$, $p = .015$; Trial, $\chi^2(1) = 1.58$, $p = .209$; Task × Trial, $\chi^2(1) = 8.27$, $p = .004$.

**Table C9**

*Binomial Mixed-Effects Model Predicting Choice of the Riskier Distribution in Experiment 2: Task, Comparison and Trial, Random Intercepts and Random Slopes for Task*

| **Fixed effects** | **OR** | **95% CI** | ***z*** | ***p*** |
|---|---|---|---|---|
| Intercept | 1.77 | [0.74, 4.23] | 1.29 | .197 |
| Task: Together | 1.00 | [0.55, 1.85] | 0.01 | .989 |
| Comparison: 2 vs 8 | 0.77 | [0.61, 0.96] | −2.31 | .021 |
| Comparison: 4 vs 6 | 0.73 | [0.58, 0.91] | −2.82 | .005 |
| Trial | 2.04 | [1.30, 3.22] | 3.08 | .002 |
| Task: Together × Trial | 0.38 | [0.20, 0.71] | −3.02 | .003 |
| **Random effects** | **Variance** | | | |
| Participant (intercept) | 3.44 | | | |
| Task (slope) | 1.18 | | | |

*Note.* OR = odds ratios; CI = confidence interval (Wald). Outcome = choosing the riskier distribution. Reference levels: Task Alone, Comparison 0 vs 2. Trial = trial number as a proportion of the experiment (0–1), so its OR is the change across the whole experiment. Fixed effects as in Table C8. Correlation between random effects: intercept and Task, $r = -.40$. Adding the random slope for Task improved the model, $\chi^2(2) = 94.41$, $p < .001$ (likelihood-ratio test against Table C8). Because the model contains interactions, each main-effect row is the effect at the reference level of the other predictors (Task Alone, Comparison 0 vs 2) and at the start of the experiment (Trial = 0). Overall tests (sequential Wald tests, each term after those listed before it): Task, $\chi^2(1) = 3.09$, $p = .079$; Comparison, $\chi^2(2) = 8.81$, $p = .012$; Trial, $\chi^2(1) = 1.69$, $p = .193$; Task × Trial, $\chi^2(1) = 9.10$, $p = .003$.

**Table C10**

*Binomial Mixed-Effects Model Predicting Performance (Number of Boxes Cleared) in Experiment 2: Task and Distribution, Random Intercepts Only*

| **Fixed effects** | **OR** | **95% CI** | ***z*** | ***p*** |
|---|---|---|---|---|
| Intercept | 6.96 | [5.10, 9.51] | 12.74 | <.001 |

| | | | | |
|---|---|---|---|---|
| Task: Together | 0.15 | [0.13, 0.16] | −37.55 | <.001 |
| Distribution: 2 | 0.99 | [0.89, 1.10] | −0.15 | .884 |
| Distribution: 4 | 0.93 | [0.83, 1.04] | −1.33 | .184 |
| Distribution: 6 | 1.14 | [1.02, 1.28] | 2.24 | .025 |
| Distribution: 8 | 1.11 | [0.99, 1.24] | 1.75 | .080 |
| Task: Together × Distribution: 2 | 1.02 | [0.90, 1.16] | 0.36 | .722 |
| Task: Together × Distribution: 4 | 1.10 | [0.96, 1.27] | 1.38 | .166 |
| Task: Together × Distribution: 6 | 0.81 | [0.71, 0.94] | −2.89 | .004 |
| Task: Together × Distribution: 8 | 0.87 | [0.76, 1.00] | −1.96 | .050 |
| **Random effects** | **Variance** | | | |
| Participant | 0.43 | | | |

*Note.* OR = odds ratios; CI = confidence interval (profile likelihood). Performance = number of boxes cleared out of the maximum possible of 10 on each trial. Distribution = reward distribution played on the trial (chosen on choice trials, assigned on no-choice trials). Reference levels: Task Alone, Distribution 0. Because the model contains interactions, each main-effect row is the effect at the reference level of the other predictors (Task Alone, Distribution 0). Overall tests (sequential Wald tests, each term after those listed before it): Task, $\chi^2(1) = 8182.36$, $p < .001$; Distribution, $\chi^2(4) = 0.65$, $p = .958$; Task × Distribution, $\chi^2(4) = 25.89$, $p < .001$.

**Table C11**

*Binomial Mixed-Effects Model Predicting Performance (Number of Boxes Cleared) in Experiment 2: Task, Distribution and Trial, Random Intercepts Only*

| **Fixed effects** | **OR** | **95% CI** | ***z*** | ***p*** |
|---|---|---|---|---|
| Intercept | 4.82 | [3.51, 6.62] | 10.10 | <.001 |
| Task: Together | 0.16 | [0.14, 0.18] | −29.62 | <.001 |
| Distribution: 2 | 0.98 | [0.88, 1.08] | −0.44 | .662 |
| Distribution: 4 | 0.92 | [0.82, 1.03] | −1.46 | .146 |
| Distribution: 6 | 1.12 | [1.00, 1.26] | 1.94 | .053 |
| Distribution: 8 | 1.09 | [0.97, 1.22] | 1.45 | .146 |
| Trial | 2.22 | [1.97, 2.50] | 13.10 | <.001 |
| Task: Together × Distribution: 2 | 1.04 | [0.91, 1.18] | 0.58 | .565 |
| Task: Together × Distribution: 4 | 1.10 | [0.96, 1.27] | 1.40 | .162 |
| Task: Together × Distribution: 6 | 0.83 | [0.72, 0.96] | −2.56 | .010 |
| Task: Together × Distribution: 8 | 0.88 | [0.77, 1.02] | −1.74 | .083 |
| Task: Together × Trial | 0.78 | [0.68, 0.90] | −3.31 | <.001 |
| **Random effects** | **Variance** | | | |
| Participant | 0.43 | | | |

*Note.* OR = odds ratios; CI = confidence interval (profile likelihood). Performance = number of boxes cleared out of the maximum possible of 10 on each trial. Distribution = reward distribution played on the trial. Reference levels: Task Alone, Distribution 0. Trial = trial number as a proportion of the experiment (0–1), so its OR is the change across the whole experiment.

Non-significant interactions were removed one at a time, starting with the highest order (likelihood-ratio tests, in order of removal): Task × Distribution × Trial, $\chi^2(4) = 9.09$, $p = .059$; Distribution × Trial, $\chi^2(4) = 6.80$, $p = .147$. Because the model contains interactions, each main-effect row is the effect at the reference level of the other predictors (Task Alone, Distribution 0) and at the start of the experiment (Trial = 0). Overall tests (sequential Wald tests, each term after those listed before it): Task, $\chi^2(1) = 7979.27$, $p < .001$; Distribution, $\chi^2(4) = 0.64$, $p = .958$; Trial, $\chi^2(1) = 330.72$, $p < .001$; Task × Distribution, $\chi^2(4) = 22.85$, $p < .001$; Task × Trial, $\chi^2(1) = 10.93$, $p < .001$.

**Table C12**

*Binomial Mixed-Effects Model Predicting Performance (Number of Boxes Cleared) in Experiment 2: Task, Distribution and Trial, Random Intercepts and Random Slopes for Task*

| Fixed effects | OR | 95% CI | $z$ | $p$ |
|---|---|---|---|---|
| Intercept | 9.53 | [4.25, 21.39] | 5.47 | <.001 |
| Task: Together | 0.08 | [0.04, 0.16] | −7.50 | <.001 |
| Distribution: 2 | 0.93 | [0.84, 1.04] | −1.20 | .229 |
| Distribution: 4 | 0.92 | [0.82, 1.04] | −1.36 | .173 |
| Distribution: 6 | 1.02 | [0.91, 1.16] | 0.38 | .704 |
| Distribution: 8 | 0.99 | [0.88, 1.12] | −0.14 | .891 |
| Trial | 2.43 | [2.14, 2.75] | 13.79 | <.001 |
| Task: Together × Distribution: 2 | 1.08 | [0.95, 1.23] | 1.15 | .248 |
| Task: Together × Distribution: 4 | 1.09 | [0.94, 1.26] | 1.16 | .245 |
| Task: Together × Distribution: 6 | 0.94 | [0.82, 1.09] | −0.77 | .443 |
| Task: Together × Distribution: 8 | 1.01 | [0.87, 1.17] | 0.16 | .876 |
| Task: Together × Trial | 0.70 | [0.60, 0.81] | −4.69 | <.001 |
| **Random effects** | **Variance** | | | |
| Participant (intercept) | 3.31 | | | |
| Task (slope) | 2.11 | | | |

*Note.* OR = odds ratios; CI = confidence interval (Wald). Performance = number of boxes cleared out of the maximum possible of 10 on each trial. Distribution = reward distribution played on the trial. Reference levels: Task Alone, Distribution 0. Trial = trial number as a proportion of the experiment (0–1), so its OR is the change across the whole experiment. Fixed effects as in Table C11. Correlation between random effects: intercept and Task, $r = -.98$. Adding the random slope for Task improved the model, $\chi^2(2) = 1742.03$, $p < .001$ (likelihood-ratio test against Table C11). Because the model contains interactions, each main-effect row is the effect at the reference level of the other predictors (Task Alone, Distribution 0) and at the start of the experiment (Trial = 0). Overall tests (sequential Wald tests, each term after those listed before it): Task, $\chi^2(1) = 63.24$, $p < .001$; Distribution, $\chi^2(4) = 0.64$, $p = .959$; Trial, $\chi^2(1) = 329.05$, $p < .001$; Task × Distribution, $\chi^2(4) = 5.55$, $p = .235$; Task × Trial, $\chi^2(1) = 22.01$, $p < .001$.

### D. Trial-by-trial analysis

#### Experiment 1

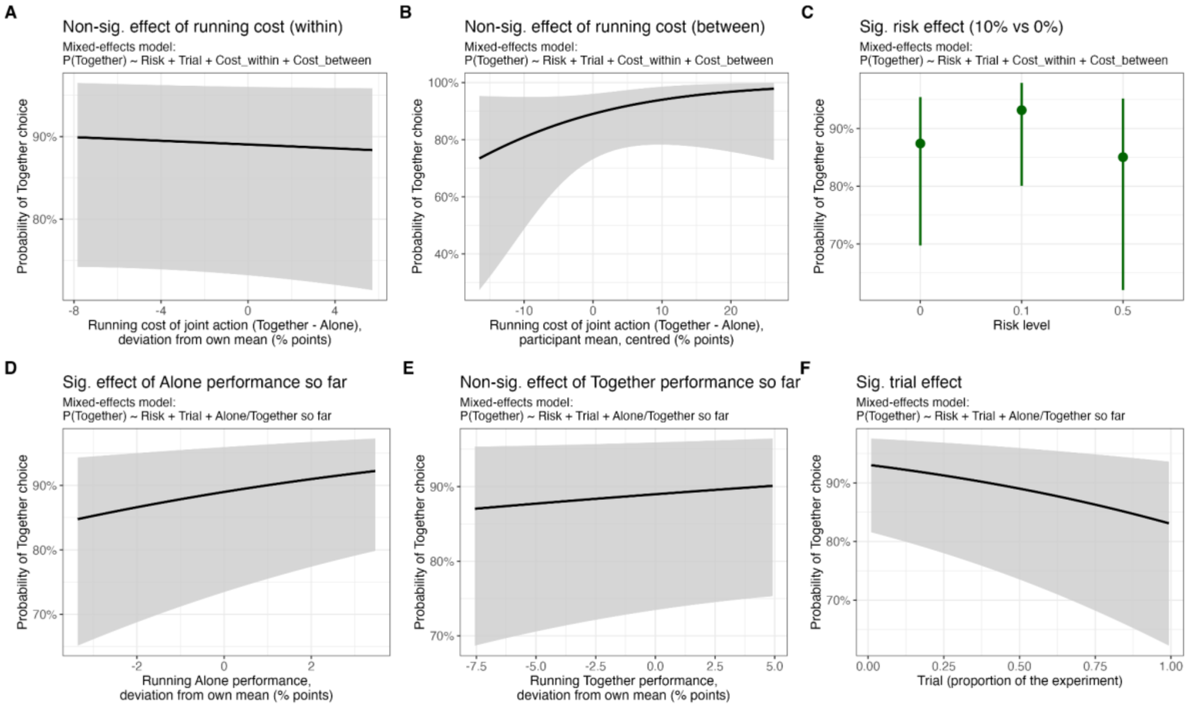



**Figure SI D1.** Model-predicted probability of choosing the Together task as a function of running performance (Experiment 1).
Panels A–C show the model that includes the running cost of joint action (running average of Together performance minus running average of Alone performance). **(A)** shows the within-participant cost, the deviation from the participant's own mean. **(B)** shows the between-participant cost, the participant's mean centred across participants. **(C)** shows risk level. Panels D–F show the model that includes running averages of Alone and Together performance as separate predictors. (**D)** shows running Alone performance and **(E)** running Together performance, each as the within-participant deviation from the participant's own mean. **(F)** shows trial, as a proportion of the experiment. Running averages are based on all earlier choice and no-choice trials and are expressed in percentage points. In A, D and E the x-axis is limited to the central 95% of observed values. Predictions are for a typical participant (random effects set to zero), averaged over the other predictors. Lines and points show predicted probabilities; shaded bands and error bars show 95% confidence intervals. "Sig." and "Non-sig." refer to the Wald test of the plotted predictor ($p < .05$).

#### Experiment 2

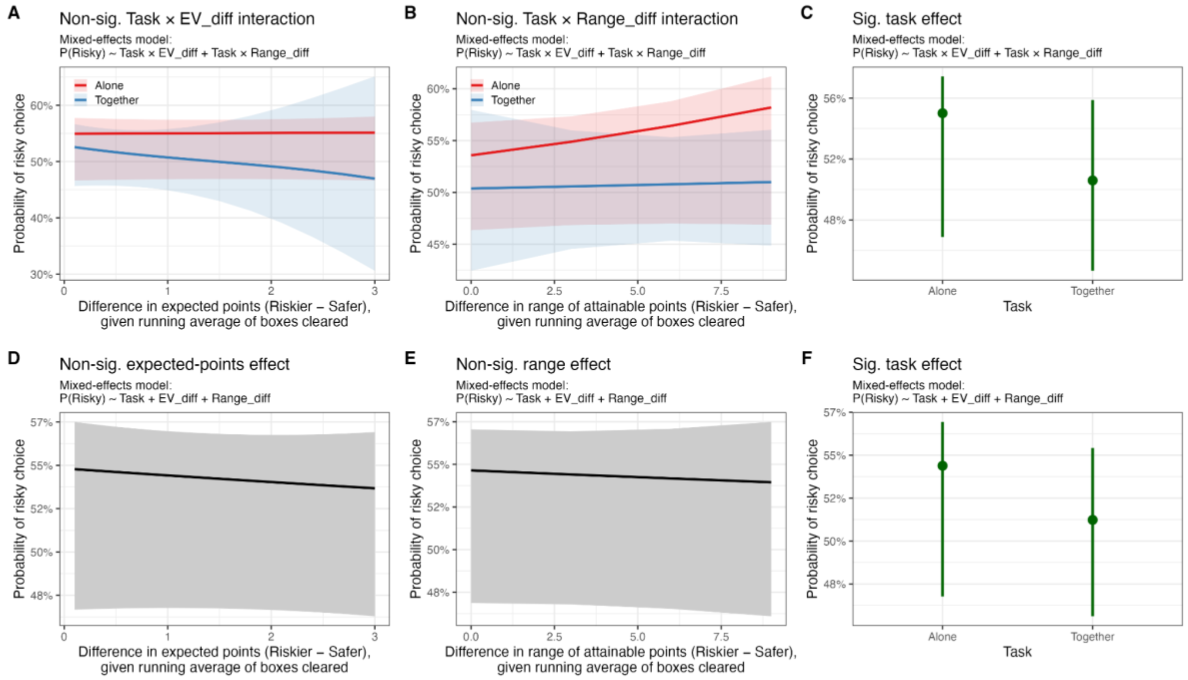


***Figure SI D2.*** Model-predicted probability of choosing the riskier distribution as a function of the expected-points and range differences between the two distributions..
Panels A–C show the model with interactions between task and both differences (risky choice ~ Task × expected-points difference + Task × range difference). (A) shows the expected-points difference, that is, how many more points the riskier distribution was expected to yield than the safer one, and (B) the range difference, that is, how much wider the range of attainable points (maximum − minimum) was for the riskier distribution, each for alone (red) and together (blue) trials. (C) shows the task. Panels D–F show the model without interactions (risky choice ~ Task + expected-points difference + range difference): (D) expected-points difference, (E) range difference and (F) task. Both differences were calculated on each trial for the number of boxes the dyad was expected to clear, given its running average of boxes cleared in that task on earlier trials. Models included random intercepts for dyads and were fitted to choice trials. Predictions are population-level estimates averaged over dyads (bias-corrected for the variance of the random intercepts), with the other continuous predictor at its mean and task at Alone where not plotted. Lines and points show predicted probabilities, and shaded bands and error bars show 95% confidence intervals. "Sig." and "Non-sig." in the panel titles refer to the Wald test of the plotted effect ($p < .05$).

#### E. Reinforcement Learning Models

##### Models

We fitted simple reinforcement-learning models to test whether choices of task mode (Experiment 1) and of reward distribution (Experiment 2) depended on the points earned, beyond a stable preference. Values were updated after every trial, importantly including No Choice trials, because those trials provide relevant experience regarding the value of options, but only Choice trials are fitted (contribute to the likelihood). Below, we describe the fitted models for each experiment and the research questions they address. However, we note that the experiments were not designed to quantify learning or distinguish between these specific models, so, given the relatively small number of trials per participant across conditions (as well as the large bias in Experiment 1), the learning rate differences across contexts are only weakly estimable at the individual level. Therefore, we also fitted hierarchical Bayesian models in Stan (Carpenter et al., 2017). Similarly, we acknowledge that models which explicitly track uncertainty (e.g., Bayesian learner models) could test more directly how uncertainty about joint outcomes shapes choices when paired with a suitable experimental design. The fitted models address the following questions:

*Experiment 1:* Does feedback about the points earned alone and together shape the choice to act together beyond a stable preference (M1 vs. M0)? Is learning faster or slower at higher risk (M2 vs. M1)? If choices differ between risk levels, is that due to learning or to a risk-specific stable preference (M2 vs. M0-risk)? Aare outcomes of together trials learned from at a different rate than outcomes of alone trials (M3 vs. M1)?

*Experiment 2:* Do the points won from each distribution shape choices beyond a stable risk preference (M1 vs. M0)? Is learning faster or slower when working together (M2 vs. M1)? And is an alone–together difference due to learning or to a condition-specific risk preference (M2 vs. M2b; M2b vs. M0-cond)?

| Model | Description |
| --- | --- |
| **Experiment 1: choosing between acting alone and acting together** | |
| **M0<br>Stable bias** | A stable together bias<br>$P(T) = \sigma(b)$ |
| **M0-risk<br>Bias by risk** | A separate stable preference for each risk level<br>$P(T \mid s) = \sigma(b_s)$ |
| **M1<br>learning** | In addition to a stable bias, values of Alone and Together trials are learned from points earned<br>$Q(s,a) \leftarrow Q(s,a) + \alpha[r - Q(s,a)]$<br>$P(T \mid s) = \sigma(\beta[Q(s,T) - Q(s,A)] + b)$ |
| **M2<br>α by risk** | As M1, but the learning rate differs between risk levels (context-dependent learning).<br>$Q(s,a) \leftarrow Q(s,a) + \alpha_s[r - Q(s,a)]$<br>$P(T \mid s) = \sigma(\beta[Q(s,T) - Q(s,A)] + b)$ |
| **M3<br>α by task mode** | As M1, but outcomes of together and alone trials are learned at different rates.<br>$Q(s,a) \leftarrow Q(s,a) + \alpha_a[r - Q(s,a)]$<br>$P(T \mid s) = \sigma(\beta[Q(s,T) - Q(s,A)] + b)$ |
| **Experiment 2: choosing between a riskier and a safer reward distribution** | |
| **M0<br>Stable bias** | A stable preference for the riskier distribution.<br>$P(R) = \sigma(b)$ |
| **M0-cond<br>Bias by condition** | A separate stable risk preference when working Alone vs. Together<br>$P(R \mid c) = \sigma(b_c)$ |
| **M1<br>Q-learning** | The value of each distribution is learned from points earned, on top of a stable risk bias.<br>$Q(c,\ell) \leftarrow Q(c,\ell) + \alpha[r - Q(c,\ell)]$<br>$P(R \mid c) = \sigma(\beta[Q(c,R) - Q(c,S)] + b)$ |
| **M2<br>α by condition** | As M1, but the learning rate differs when working Alone vs. Together (context-dependent learning).<br>$Q(c,\ell) \leftarrow Q(c,\ell) + \alpha_c[r - Q(c,\ell)]$<br>$P(R \mid c) = \sigma(\beta[Q(c,R) - Q(c,S)] + b)$ |
| **M2b<br>Bias by condition** | As M1, but the stable risk bias (not the learning rate) differs between Alone and Together.<br>$Q(c,\ell) \leftarrow Q(c,\ell) + \alpha[r - Q(c,\ell)]$<br>$P(R \mid c) = \sigma(\beta[Q(c,R) - Q(c,S)] + b_c)$ |

**Table SI E1.** Reinforcement-learning models fitted to the individual data of each participant in Experiments 1 and 2. Parameters were estimated separately for each participant (maximum a posteriori). **Notation.** $\boldsymbol{\sigma}$ = logistic function, $\sigma(x) = 1 / (1 + e^{-x})$; **Q** = learned value of an option; **r** = points earned on the trial ÷ 10; $\boldsymbol{\alpha}$ = learning rate (0–1); $\boldsymbol{\beta}$ = inverse temperature: weight of learned values in the choice; **b** = stable bias (logit units); **s** = risk level in Experiment 1: 0, 10 or 50 % broken boxes; **a** = task mode in Experiment 1: A = Alone, T = Together; **c** = condition in Experiment 2: Alone or Together; **R, S** = riskier and safer points distribution on offer.

The hierarchical models matched individual models (Table SI E1), but each decision-maker's parameters are drawn from group-level distributions, and provide group-level estimates. H0, H0-risk, H0-cond and H1 are the hierarchical versions of M0, M0-risk, M0-cond and M1. The other models extend H1 by letting parameters differ between contexts. In Experiment 1, these are the bias (H-bias) or both the learning rate and the bias (H-risk) by risk level, or the learning rate by task mode (H-mode). In Experiment 2, they are the bias (H-bias), the learning rate and bias (H-cond), the inverse temperature and bias (H-β), or all three (H-cond-β) by task.

A bias toward the riskier option assumes that a decision-maker prefers the riskier distribution to the same degree in all three pairs. A risk preference could also take the form of a preferred, maximal risk level: a decision-maker may choose 20% over 0% but the safer distribution in the 40 vs 60% and 20 vs 80% pairs. We therefore fitted versions of all Experiment 2 models in which the bias is replaced by a preference over risk levels, $u(\ell) = -\gamma(\ell - \ell*)^2$, where $\ell*$ is the preferred risk level and $\gamma$ the curvature. If $\ell*$ lies outside the range of the distributions, the preference is monotone (always more, or always less risk). These models do not improve fit (individual BIC or hierarchical cross-validation) and are not reported.

#### Model fitting

*Individual models:* Each model was fitted by maximum a posteriori (MAP) estimation with weakly informative priors (see Table SI E2), using L-BFGS-B from 12 starting points and keeping the solution with the highest posterior probability. Initial option values were set to the average reward per trial in each experiment for both the individual and the hierarchical models. Models were compared by BIC (counting a difference above 2 as a better fit) and by random-effects Bayesian model selection (protected exceedance probabilities, pxp; Rigoux et al., 2014). We also used leave-one-block-out cross-validation, predicting the choices of each block from a model fitted to the other two. Values were updated on all trials, including those of the held-out block.

*Hierarchical models:* The hierarchical models were fitted in Stan (rstan; Carpenter et al., 2017). Each decision-maker's learning rate (on the logit scale), inverse temperature (on the log scale) and bias were drawn from normal group-level distributions. For parameters that differed between contexts, we estimated each decision-maker's value in a reference context (0% risk or the alone task) and their difference from it in each other context. We report the group means of these differences ($\mu\delta$, $\mu e$ and $\mu d$ in Table SI E2). We ran four chains of 3,000 iterations (1,500 warm-up). All models converged ($\hat{R} \leq 1.009$, effective sample size ≥ 341, no divergent transitions; Table SI E4). We report posterior medians with 95% credible intervals (CrI). Models were compared by the expected log predictive density (ELPD) in the same leave-one-block-out scheme, with four chains of 1,000 iterations per fold. Convergence was weaker in these shorter fits ($\hat{R} \leq 1.07$, effective sample size ≥ 71, two divergent transitions).

| Parameter | Individual fits (MAP) | Hierarchical fits (group level) |
| --- | --- | --- |
| Learning rate $\alpha$ | $\alpha \sim \text{Beta}(1.1, 1.1)$ | $\text{logit } \alpha_{i,k} = \theta_i + \delta_{i,k}$<br>$\mu_\theta \sim N(-1, 1.5)$, $\sigma_\theta \sim N^+(0, 1)$<br>$\mu_\delta \sim N(0, 1)$, $\sigma_\delta \sim N^+(0, 1)$ |

| | | |
|---|---|---|
| Inverse temperature $\beta$ | $\beta \sim \mathrm{Gamma}(2, \text{scale } 3)$ | $\log \beta_{i,k} = \log \beta_i + e_{i,k}$<br>$\mu_\beta \sim N(1, 1)$, $\sigma_\beta \sim N^+(0, 1)$<br>$\mu_e \sim N(0, 1)$, $\sigma_e \sim N^+(0, 1)$ |
| Bias $b$ | $b \sim N(0, 3)$ | $b_{i,k} = b_i + d_{i,k}$<br>$\mu_b \sim N(0, 2)$, $\sigma_b \sim N^+(0, 2)$<br>$\mu_d \sim N(0, 1)$, $\sigma_d \sim N^+(0, 1)$ |

**Table SI E2** *Prior Distributions*

*Note.* i = decision-maker; k = context (risk level or task mode in Experiment 1, task in Experiment 2). The deviations $\delta$, d and e are zero for the first context. $N^+$ = half-normal. Gamma(2, scale 3) has mean 6. Hierarchical models used a non-centred parameterisation.

#### Model recovery and parameter identifiability

*Individual models:* We simulated 40 data sets from each model on the decision-makers' own trial sequences, refitted all models and recorded which had the lowest BIC (Figure SI E1A, B). Learning models were simulated only from decision-makers whose fitted learning rates were all at least .05 (5–13 per model). When a simulated choice differed from the observed one, the reward was drawn from the decision-maker's own outcomes for that option and context. Data simulated from M0 were almost always recovered (100% in Experiment 1, 98% in Experiment 2). Data simulated from learning models were mostly best fit by M0 (90–100% and 45–80%), and the correct learning model was recovered in at most 10% of data sets in Experiment 1 and 18% in Experiment 2. Models with context-dependent biases were recovered in 30% (M0-risk) and 38% (M0-cond) of data sets. Cross-validation favoured M0 less, but recovery was still limited (15–55% and 28–68%). With this number of trials, BIC favours the simplest model, so the good fit of M0 does not rule out learning. The bias was recovered well (r = .91–.99) and the inverse temperature moderately (r = .54–.79), but the learning rate poorly (r = .01–.58; Figure SI E1C). We therefore estimated differences in learning rate at the group level.

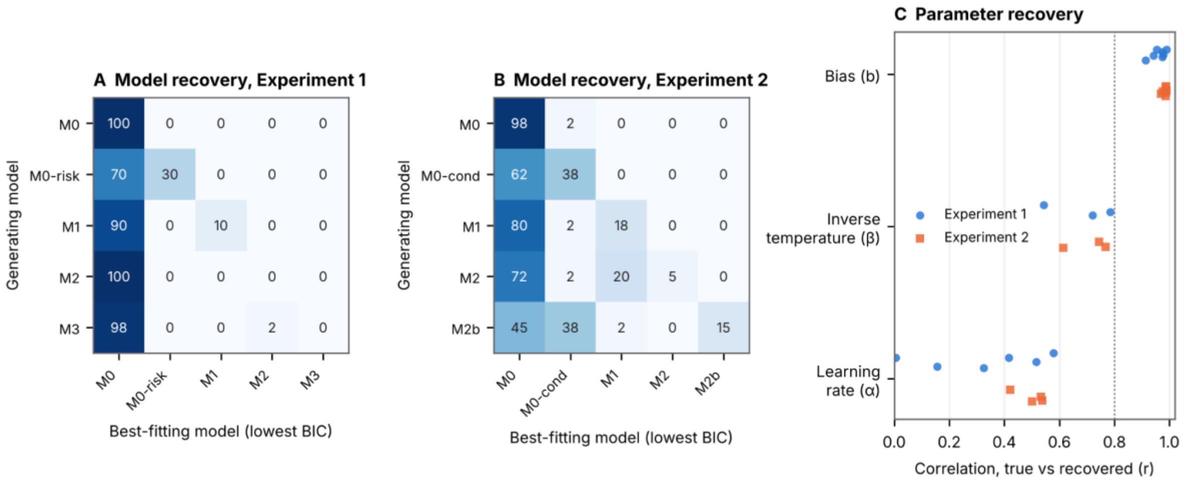


**Figure SI E1**
*Model and Parameter Recovery of the Individually Fitted Models*

*Note.* (A, B) Percentage of the 40 data sets simulated from each generating model (rows) that were best fit by each model (columns; lowest BIC). Data were simulated from the fitted parameters of each decision-maker on their own trial sequence. (C) Correlation between the true and recovered parameter values across the same data sets, for each parameter of each model in Table SI E1; the dotted line marks $r = .80$.

*Hierarchical models, Experiment 1:* We first tested whether cross-validation can distinguish learning from a stable bias, using five data sets simulated from H-risk and five from H0-risk.

Of course, results based on only this amount of simulation can only show that the model can be recovered in principle, not how reliably. H-risk predicted all five data sets with learning better ($\Delta$ELPD = 52–76), but not those without learning (−6.7 to 1.1; Figure SI E2D). The observed difference (40.4) was closer to the data sets with learning, but other gradual changes over the session could also produce it. We then refitted H-bias to six data sets with bias differences between risk levels and six without. The 10% − 0% and 50% − 10% differences were credible in all six data sets that contained them, the smaller 50% − 0% difference in none, and no false differences appeared (Figure SI E2E–G).

*Hierarchical models, Experiment 2:* We simulated six data sets per scenario from the fitted parameters and refitted the models. With a shared $\beta$ (H-cond), a learning-rate difference was credible in five of six data sets, and no false differences appeared (Figure SI E2A). When $\beta$ could also differ (H-cond-$\beta$), there were again no false differences when none were simulated. A simulated $\beta$ difference was recovered in the correct direction in all six data sets, but was credible in only three. A simulated learning-rate difference was never credible and was partly attributed to $\beta$ (mean estimates: learning rate −0.90, true −2.31; $\beta$ −1.06, true 0; Figure SI E2B, C). The observed pattern most resembles a $\beta$ difference, but the two mechanisms cannot be fully separated.

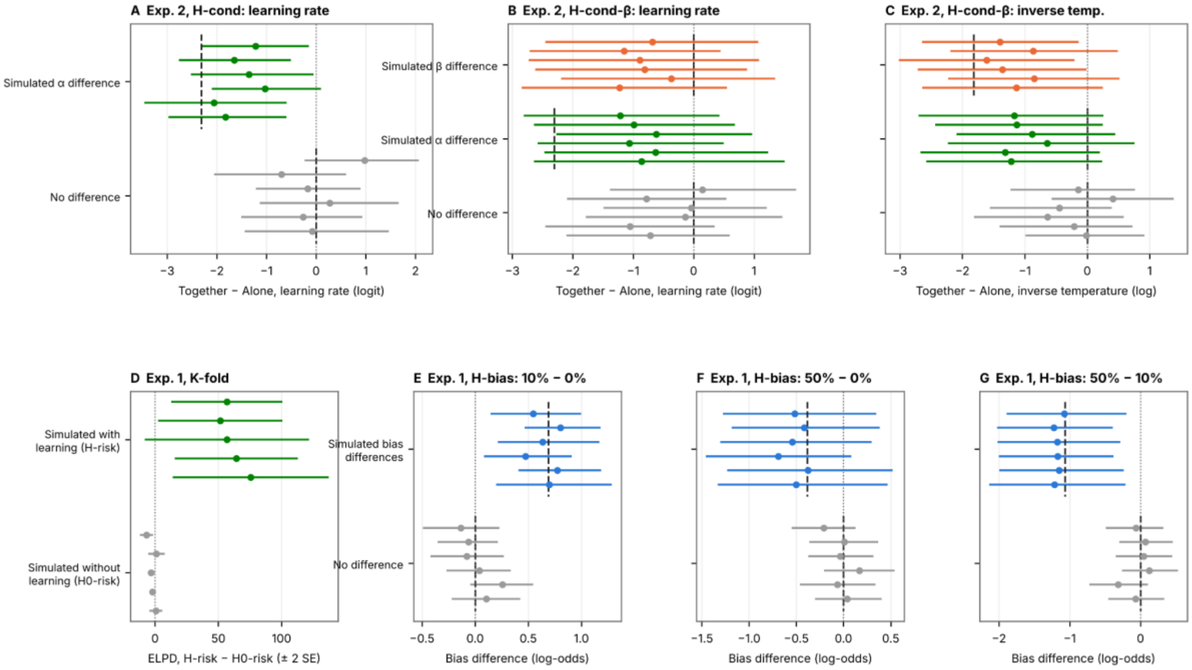


**Figure SI E2**

*Recovery of Group-Level Differences in the Hierarchical Models*

*Note.* Points and bars show posterior medians and 95% credible intervals, except in D; each row is one simulated data set. (A) Learning-rate difference in H-cond (learning rate and bias by task, one $\beta$), fitted to data with and without a learning-rate difference. (B) Learning-rate and (C) inverse-temperature differences in H-cond-$\beta$ (learning rate, bias and $\beta$ by task), fitted to data with a $\beta$ difference, a learning-rate difference or neither. (D) Experiment 1: K-fold ELPD difference between H-risk and the no-learning H0-risk (± 2 SE), for five data sets simulated from each model. (E–G) Experiment 1: group-level bias differences between risk levels in H-bias, for six data sets simulated from H-bias (with differences) and six from H1 (without). Dashed lines mark the simulated (true) difference and dotted lines mark zero.

#### Results: Experiment 1

*Individual fits:* M0 best fit 14 of 20 decision-makers (Table SI E3, Figure SI E3), and it was the most frequent in the random-effects model selection (expected frequency .60, pxp > .99). M0-risk had the lowest summed BIC because it fit a few decision-makers much better. Adding learning rarely improved fit: M1 was better than M0 for 2 decision-makers and worse for 17 ($\Delta$BIC > 2). Letting the learning rate differ by risk level (M2 vs. M1) or task mode (M3 vs. M1) improved fit for only 4 decision-makers each. In cross-validation, M2 had the highest summed log-likelihood, closely followed by M3 and M0-risk, but no paired difference was reliable across decision-makers (Wilcoxon $p \geq .31$). In M1, the bias was large (median $b = 2.60$) and the learning rate low (median $\alpha = .03$, interquartile range .01–.27). Learning rates in M2 differed between risk levels (Friedman $\chi^2(2) = 13.3$, $p = .001$), but we do not interpret this because they were poorly recovered. Learning rates in M3 did not differ between alone and together outcomes (Wilcoxon $p = .11$).

| Model | *k* | Summed BIC | ΔBIC | Best fit (BIC) | pxp (BIC) | ΔCV log-lik. | Best (CV) | pxp (CV) |
| --- | --- | --- | --- | --- | --- | --- | --- | --- |
| Experiment 1 | | | | | | | | |
| M0 | 1 | 2,223.3 | 79.0 | 14 | 1.00 | −82.6 | 8 | 0.21 |
| M0-risk | 3 | 2,144.2 | 0.0 | 2 | 0.00 | −11.3 | 4 | 0.20 |
| M1 | 3 | 2,312.1 | 167.9 | 1 | 0.00 | −60.6 | 1 | 0.19 |
| M2 | 5 | 2,235.3 | 91.1 | 2 | 0.00 | 0 | 3 | 0.21 |
| M3 | 4 | 2,172.4 | 28.2 | 1 | 0.00 | −8.3 | 4 | 0.20 |
| Experiment 2 | | | | | | | | |
| M0 | 1 | 3,034.1 | 72.7 | 11 | 0.85 | −14.6 | 5 | 0.10 |
| M0-cond | 2 | 2,961.4 | 0.0 | 6 | 0.15 | −18.6 | 8 | 0.60 |
| M1 | 3 | 3,144.5 | 183.1 | 2 | 0.00 | 0 | 3 | 0.11 |
| M2 | 4 | 3,151.1 | 189.7 | 1 | 0.00 | −1.4 | 3 | 0.10 |
| M2b | 4 | 3,088.2 | 126.8 | 0 | 0.00 | −11.2 | 1 | 0.09 |

**Table SI E3** *Model Comparison of the Individually Fitted Models*

*Note.* *k* = number of parameters. ΔBIC = summed BIC minus that of the best model (lower is better). Best fit = number of decision-makers (of 20) best fit by the model (lowest BIC). pxp = protected exceedance probability from random-effects Bayesian model selection. ΔCV log-lik. = summed held-out log-likelihood (leave-one-block-out cross-validation) minus that of the best model (higher is better). Best (CV) = number of decision-makers whose held-out choices were best predicted by the model.

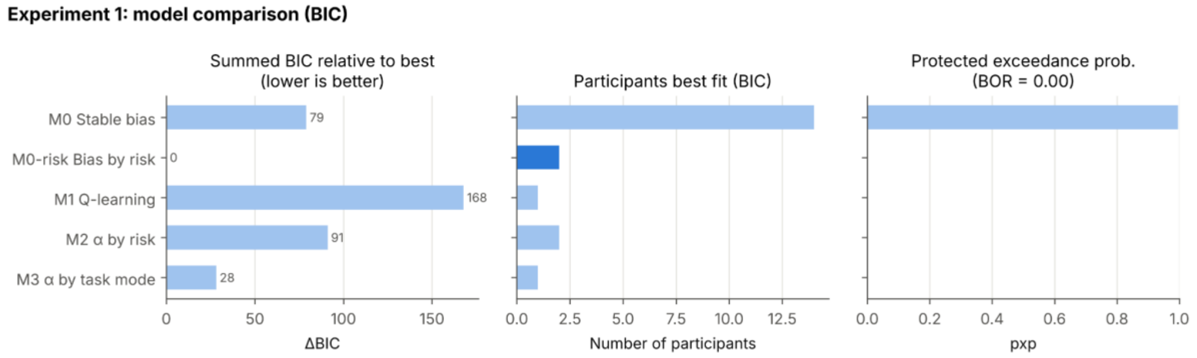


**Figure SI E3** *Model Comparison of the Individually Fitted Models in Experiment 1*

*Note.* Summed BIC relative to the best model, number of decision-makers best fit by each model, and protected exceedance probability (BOR = Bayesian omnibus risk).

*Hierarchical fits:* At the group level, decision-makers were biased toward acting together (H1: $b = 2.48$, 95% CrI [1.14, 3.79]), with large differences between individuals (H-bias: SD = 2.45 [1.59, 3.84]). In H-bias, the bias was 2.83 [1.69, 4.02] at 0%, 3.49 [2.30, 4.73] at 10% and 2.50 [1.14, 3.92] at 50% risk (Figure SI E4A). It was higher at 10% than at 0% risk (10% − 0%: 0.66 [0.19, 1.21]) and lower at 50% than at 10% risk (50% − 10%: −1.02 [−1.95, −0.005]). However, these differences were not robust: only the first was credible in the model without learning (H0-risk: 0.69 [0.15, 1.27]), and neither was credible when the learning rate could also differ between risk levels (H-risk: 0.33 [−0.17, 0.87] and −0.38 [−1.17, 0.41]). Learning rates were low (H-bias: $\alpha = .036$ [.007, .153]) and did not credibly differ between risk levels (H-risk; Figure SI E4B) or between alone and together outcomes (H-mode: logit difference 0.72 [−0.59, 1.90]; Figure SI E4C).

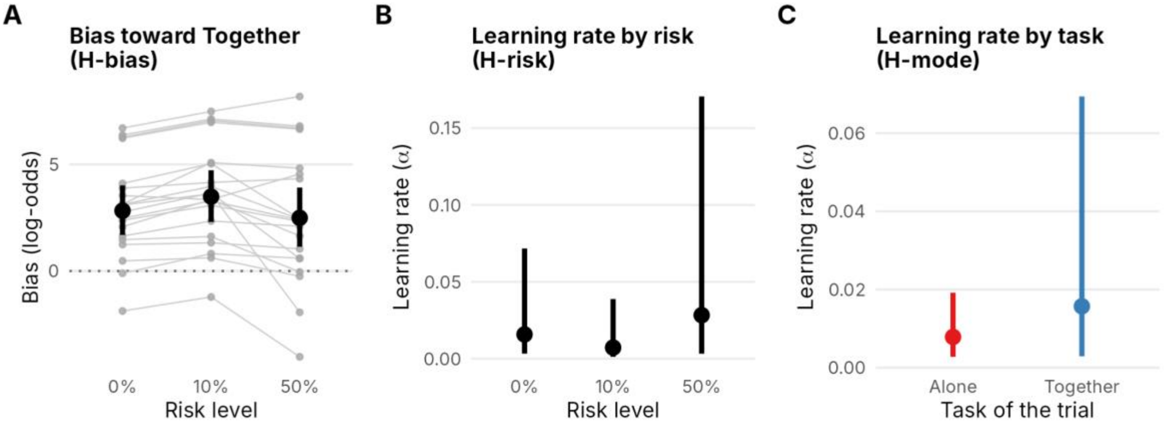


**Figure SI E4** *Hierarchical Reinforcement-Learning Models of Experiment 1*
(A) Bias toward choosing the together task at each risk level, in H-bias (bias by risk level, one learning rate). (B) Learning rate at each risk level, in H-risk (learning rate and bias by risk level). (C) Learning rate for outcomes of trials completed alone and together (H-mode). The model each panel comes from is given in its title. Large points and bars show group-level posterior medians and 95% credible intervals; small grey points show posterior medians of individual decision-makers.

In Experiment 1, H-risk predicted held-out choices best, but not clearly better than H-bias ($\Delta ELPD = -10.5$, $SE = 10.3$) or H-mode (−17.8, $SE = 14.2$; Table SI E4). H1 predicted them less well, but this difference was uncertain (−99.5, $SE = 67.9$). The best model without learning, H0-risk, was worse than H-risk by about two standard errors (−40.4, $SE = 20.4$).

#### Results: Experiment 2

*Individual fits:* M0 best fit 11 of 20 decision-makers (Table SI E3, Figure SI E5) and was also the most frequent model in the random-effects model selection, although the evidence was weaker (expected frequency = .48, pxp = .85). M0-cond was the next most frequent model (6 of 20; expected frequency = .30) and had the lowest summed BIC. Adding learning rarely improved fit: M1 was better than M0 for 4 decision-makers and worse for 16 ($\Delta BIC > 2$). Letting the learning rate differ by task (M2 vs. M1) improved fit for only 2 decision-makers, and M2 and M2b could not be distinguished for 13. In cross-validation, M1 had the highest summed log-likelihood, closely followed by M2, but no paired difference was reliable across decision-makers (Wilcoxon $p \geq .14$). Neither the learning rate (M2: $p = .41$) nor the bias (M2b: $p = .35$; M0-cond: $p = .15$) differed between the alone and together tasks.

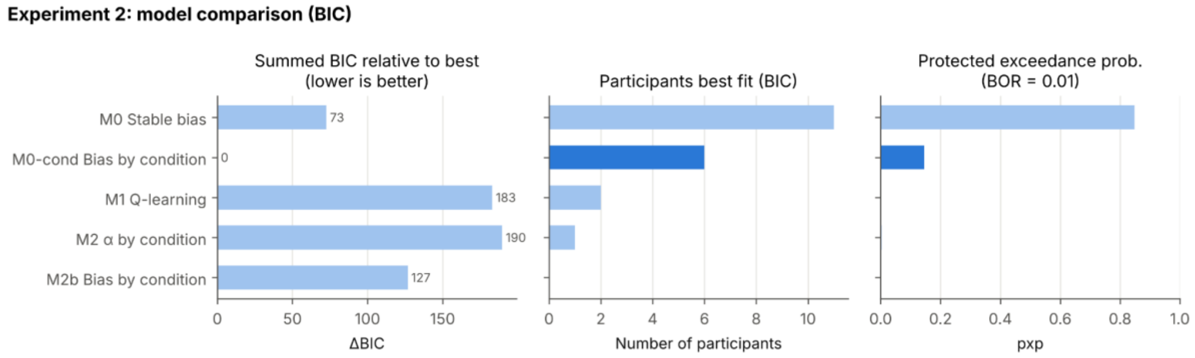


**Figure SI E5** *Model Comparison of the Individually Fitted Models in Experiment 2*
*Note.* Summed BIC relative to the best model, number of decision-makers best fit by each model, and protected exceedance probability (BOR = Bayesian omnibus risk).

*Hierarchical fits:* The group-level bias toward the riskier distribution was close to zero but varied widely between decision-makers (H-cond-β: SD = 1.78 [1.28, 2.56]). It did not credibly differ between tasks (−0.06 [−0.61, 0.48]) and was consistent within decision-makers ($r = .84$ [.75, .91]; Figure SI E6C). With a shared β (H-cond), the learning rate was lower in the together task (logit difference −1.98 [−3.52, −0.17]). When β could also differ (H-cond-β), learning rates did not credibly differ (alone: .059 [.013, .140]; together: .052 [.004, .257]; Figure SI E6A), but β was lower in the together task (alone: 2.09 [0.58, 7.16]; together: 0.39 [0.07, 2.04]; log difference −1.67 [−2.86, −0.48]; Figure SI E6B). H-β gave a similar difference (−1.72 [−2.85, −0.78]). Learned values therefore appeared to influence choices less in the together task, although α and β could not be fully separated.

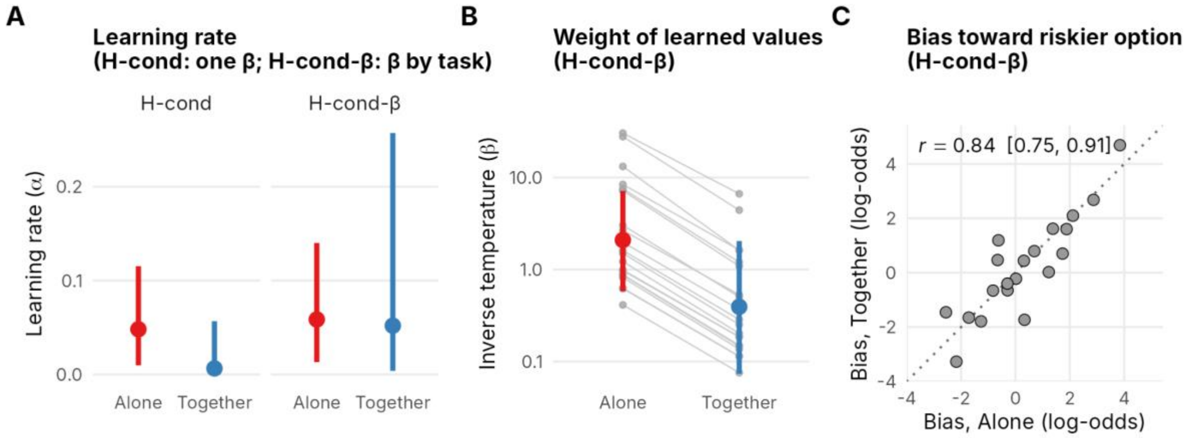


**Figure SI E6** *Hierarchical Reinforcement-Learning Models of Experiment 2*

(A) Learning rate in the alone and together tasks when β is shared between tasks (H-cond, left) and when β is estimated separately for each task (H-cond-β, right). (B) Inverse temperature β by task (log scale), and (C) bias toward the riskier distribution in each task for each decision-maker, in H-cond-β. Large points and bars show group-level posterior medians and 95% credible intervals; grey points show posterior medians of individual decision-makers. In C, the dotted line marks equal bias in both tasks, and *r* is the posterior correlation across decision-makers.

In Experiment 2, H-cond-β predicted best, closely followed by H-β (−2.7, SE = 7.1), H-cond (−7.8, SE = 11.2) and H-bias (−10.9, SE = 14.0). The best model without learning, H0-cond, was not clearly worse (−30.3, SE = 24.7). Because each fold was one block, learning models may also have gained from capturing gradual changes over the session, so their advantage is not specific evidence for learning from points.

| Model | $\hat{R}$ (largest) | ESS (smallest) | ELPD (K-fold) | ΔELPD (SE) |
|---|---|---|---|---|
| Experiment 1 | | | | |
| H0 | 1.003 | 563 | −1,106.7 | −134.5 (71.2) |
| H0-risk | 1.006 | 636 | −1,012.6 | −40.4 (20.4) |
| H1 | 1.002 | 992 | −1,071.7 | −99.5 (67.9) |
| H-bias | 1.002 | 1,546 | −982.7 | −10.5 (10.3) |
| H-risk | 1.005 | 776 | −972.2 | 0 |
| H-mode | 1.003 | 1,875 | −990.0 | −17.8 (14.2) |
| Experiment 2 | | | | |
| H0 | 1.009 | 341 | −1,582.2 | −68.4 (30.80) |
| H0-cond | 1.002 | 1,097 | −1,544.2 | −30.3 (24.7) |
| H1 | 1.006 | 646 | −1,564.2 | −50.4 (28.4) |
| H-bias | 1.004 | 649 | −1,524.7 | −10.9 (14.0) |
| H-cond | 1.007 | 876 | −1,521.7 | −7.8 (11.2) |
| H-β | 1.003 | 966 | −1,516.6 | −2.7 (7.1) |
| H-cond-β | 1.006 | 759 | −1,513.9 | 0 |

**Table SI E4** *Convergence and K-Fold Cross-Validation of the Hierarchical Models*

*Note.* $\hat{R}$ and ESS = largest potential scale reduction factor and smallest effective sample size of the group-level parameters of the full fit; no model had divergent transitions. ELPD (K-fold) = expected log predictive density of the held-out choices, leaving out one experimental block at a time (three folds), summed over folds and decision-makers (higher is better). ΔELPD = difference from the best model of each experiment (*SE* of the difference across the 20 decision-makers in parentheses).

#### F. Relating task performance to demographic factors and self-reports

##### Experiment 1

As illustrated in Figure SI F1A-C, decision-makers found the task just as enjoyable when they decided to complete it alone vs. together (Wilcoxon signed-rank test; $V = 90$, $p = .85$). However, they found completing the task together both more tiring ($V = 16.5$, $p = .003$) and difficult ($V = 2.5$, $p < .001$). Ratings of the quality of coordination ($V = 81.5$, $p = .49$) and difficulty ($V = 44$, $p = .94$; see Figure SI F1D-E) were comparable for participants assigned the decision-maker role and partners.

Spearman correlations between the mean number of boxes cleared and difficulty (Alone: $rs = .22$, $p = .34$; Together: $rs = .19$, $p = .42$), tiredness (Alone: $rs = -.35$, $p = .13$; Together: $rs = .10$, $p = .68$), and enjoyment (Alone: $rs = .12$, $p = .62$; Together: $rs = .26$, $p = .27$) were all non-significant (see Figure SI F2A-C). The extent to which performance decreased in Together trials relative to Alone trials was not significantly linked to the reported difference in difficulty between tasks ($rs = -.24$, $p = .31$; Figure SI F2D), or to the decision-maker's rating of coordination difficulty ($rs = -.17$, $p = .47$; Figure SI F2E). However, dyads whose performance decreased less were rated by the decision-maker as better coordinated ($rs = .48$, $p = .032$; Figure SI F2F).

No relationship was found between differences in self-reported difficulty ratings across trial types and the choice to complete the task together, $rs(18) = -.38$, $p = .097$ (see Figure F3A). Older decision-makers tended to choose to perform the task together more often ($rs = .50$, $p = .026$; Figure F3B), but no significant difference was detected between genders ($W = 55.5$, $p = .410$; Figure F3C).

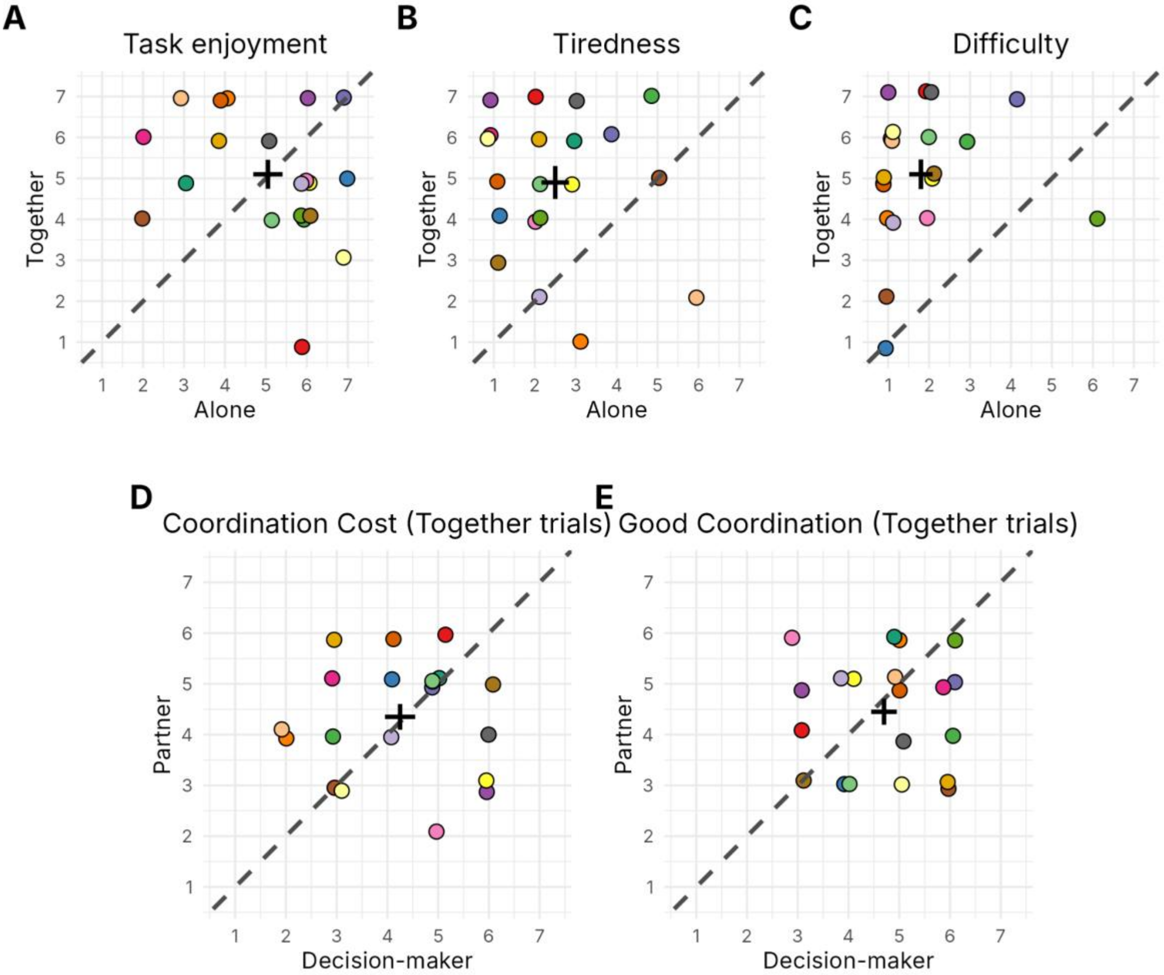


***Figure SI F1.*** Self-reported experience after Experiment 1.
**(A–C)** The decision-maker's ratings of (A) enjoyment, (B) tiredness and (C) difficulty for Alone and Together trials. **(D, E)** Ratings of the decision-maker and their partner for coordination (D) difficulty and (E) efficiency. All ratings were made on a scale from 1 (*[not at all]*) to 7 (*[very much]*). In all panels, the dashed identity line marks equal ratings, and black crosses denote the mean ± SE. Colours identify pairs across all figures, and dyads (circles) are jittered slightly for better visualisation.

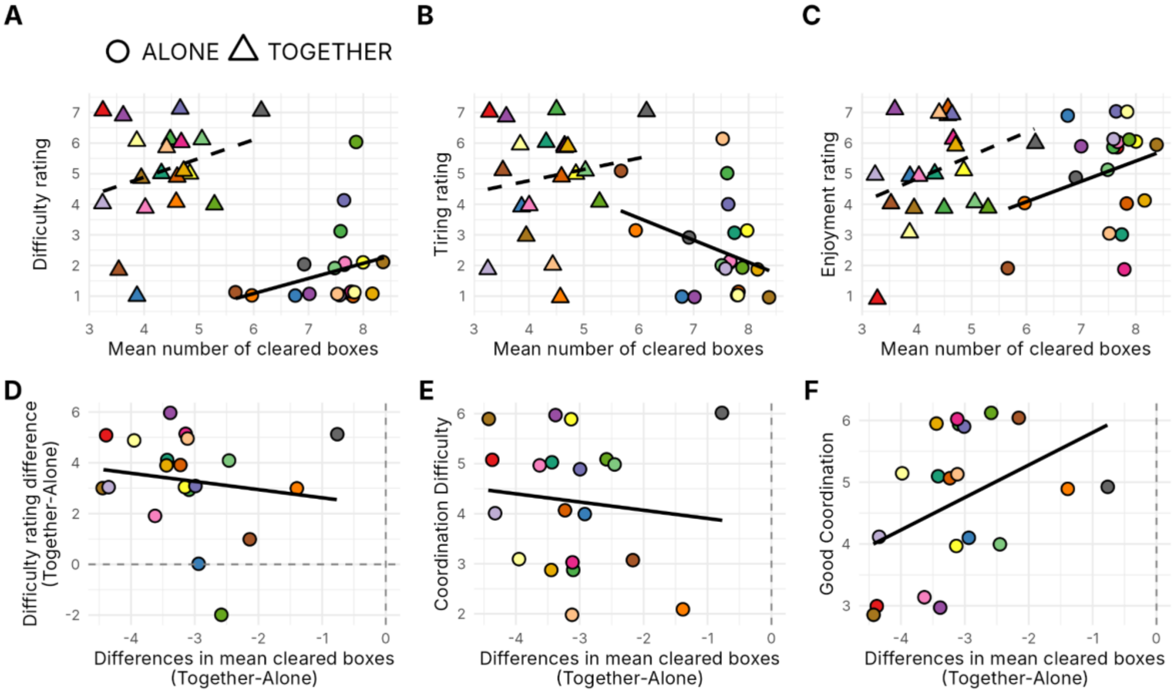



***Figure SI F2.*** Self-reported experience and task performance in Experiment 1 (N = 20 pairs). **(A–C)** The decision-maker's ratings of (A) difficulty, (B) tiredness and (C) enjoyment, from 1 (*[not at all]*) to 7 (*[very much]*), against the mean number of boxes cleared in each setting. Each circle is a dyad. Triangles represent performance in Together trials, and circles represent performance in Alone trials. Crosses denote sample means +/- sem. Solid and dashed lines are least-squares fits for Alone and Together. **(D–F)** The change in performance from Alone to Together (mean boxes cleared, Together − Alone) against (D) the difference in the decision-maker's difficulty ratings (Together − Alone), (E) the decision-maker's rating of how difficult it was to coordinate, and (F) the decision-maker's rating of how well the pair was coordinated. Dashed lines mark zero. Mean boxes cleared are averaged over all trials, both choice and no-choice. Colours identify pairs across all figures, and dyads (circles) are jittered slightly for better visualisation.

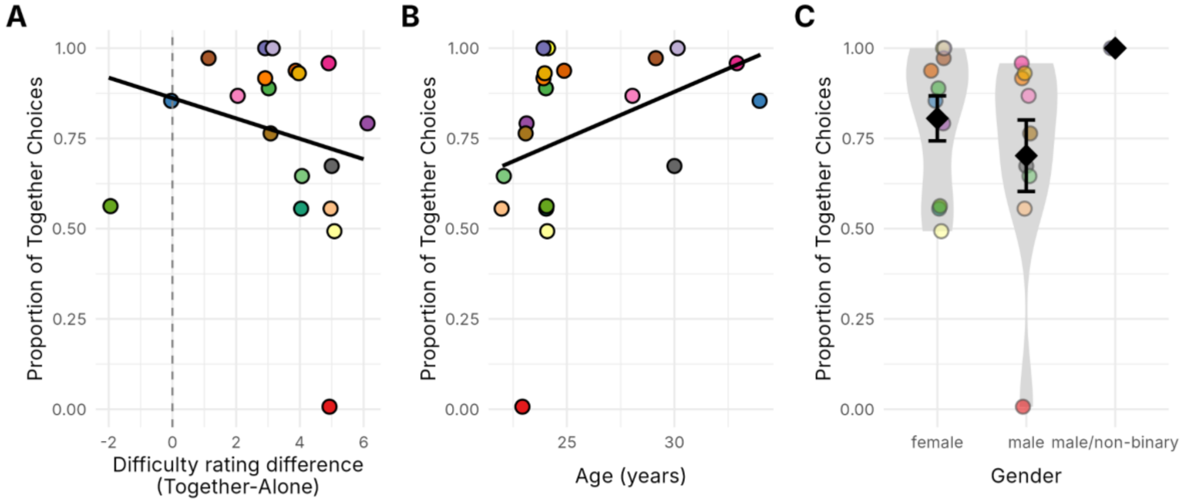



***Figure SI F3.*** Proportion of Together choices in relation to self-reported difficulty, age and gender in Experiment 1 (N = 20 pairs).

Each decision-maker's proportion of Together choices on choice trials shown **(A)** Against the difference in the decision-maker's difficulty ratings (Together − Alone), on a scale from 1 (*not at all*) to 7 (*very much*); the dashed line marks no difference. **(B)** Against the decision-maker's age. Solid lines in A and B are least-squares fits. **(C)** By the decision-maker's gender. Circles are individual decision-makers, and black diamonds with error bars show the group mean ± SE.

#### Experiment 2

Similar to Experiment 1, decision-makers found the task just as enjoyable when they were asked to complete it alone vs. together (Wilcoxon signed-rank test, $V = 63.5$, $p = .51$). However, they found completing the task together both more tiring ($V = 28.5$, $p = .024$) and difficult ($V = 0$, $p < .001$). Ratings of the difficulty ($V = 91.5$, $p = .015$) of coordination were higher for the decision-maker than the partner, but those of the quality of coordination ($V = 81.5$, $p = .83$) were comparable across roles.

In Alone trials, dyads who cleared more boxes on average rated the task as less difficult, Spearman's $rs(18) = -.57$, $p = .009$. All other correlations between the mean number of boxes cleared and self-reported experience were non-significant: difficulty in Together trials ($rs = .08$, $p = .73$), tiredness (Alone: $rs = -.32$, $p = .17$; Together: $rs = -.18$, $p = .45$), and enjoyment (Alone: $rs = .12$, $p = .63$; Together: $rs = .14$, $p = .56$). The extent to which performance decreased in Together trials relative to Alone trials was not significantly linked to the reported difference in difficulty between tasks ($rs = -.23$, $p = .32$), the decision-maker’s coordination difficulty ($rs = -.05$, $p = .83$), or quality ($rs = .21$, $p = .38$).

When performance was measured as points won on no-choice trials, where the distribution was assigned and points therefore did not depend on participants' choices, dyads who won more points did not make significantly more risky choices on choice trials, either in alone trials, $rs(18) = .38$, $p = .10$, or in together trials, $rs(18) = .15$, $p = .52$.

The decision-maker's age was not significantly related to the proportion of risky choices, Spearman's $rs(18) = .04$, $p = .87$ (see Figure F6A). Risky choices were descriptively similar for female ($M = .59$, $SD = .27$) and male decision-makers ($M = .49$, $SD = .41$; see Figure F6B). Because almost all decision-makers were female (17 of 20), we did not compare the two groups statistically. Spearman correlations between the decision-maker's reported general risk preference, $rs(18) = .28$, $p = .24$, and financial risk preference, $rs(18) = .30$, $p = .20$, and the proportion of risky choices in the experimental task were positive but non-significant (see Figure F6C–D).

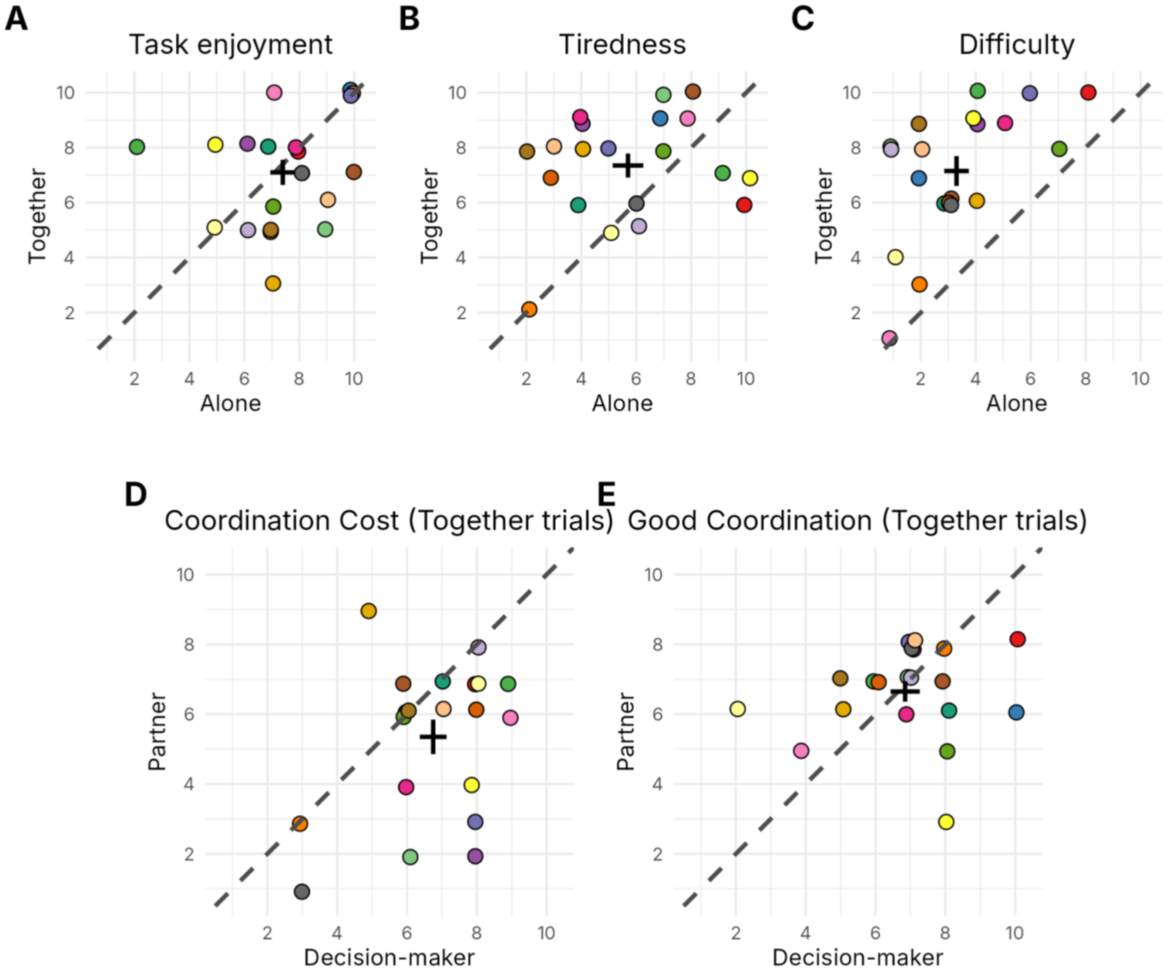


***Figure SI F4.*** Self-Reported Experience after Experiment 2.
Ratings were made after the experiment on a scale from 1 (*not at all*) to 10 (*very much*). Panels A–C show the decision-maker's ratings of how much they enjoyed the task (A), how tiring it was (B), and how difficult it was (C) when completing it alone (x-axis) and together (y-axis); only the decision-maker answered these questions. Panels D and E show how difficult it was to coordinate with the partner (D) and how well the two were coordinated (E) on Together trials, as rated by the decision-maker and the partner. The dashed line marks equal ratings on both axes, and the black cross shows the mean ± *SE* on each axis. Points are jittered slightly to reduce overlap, and colors identify dyads.

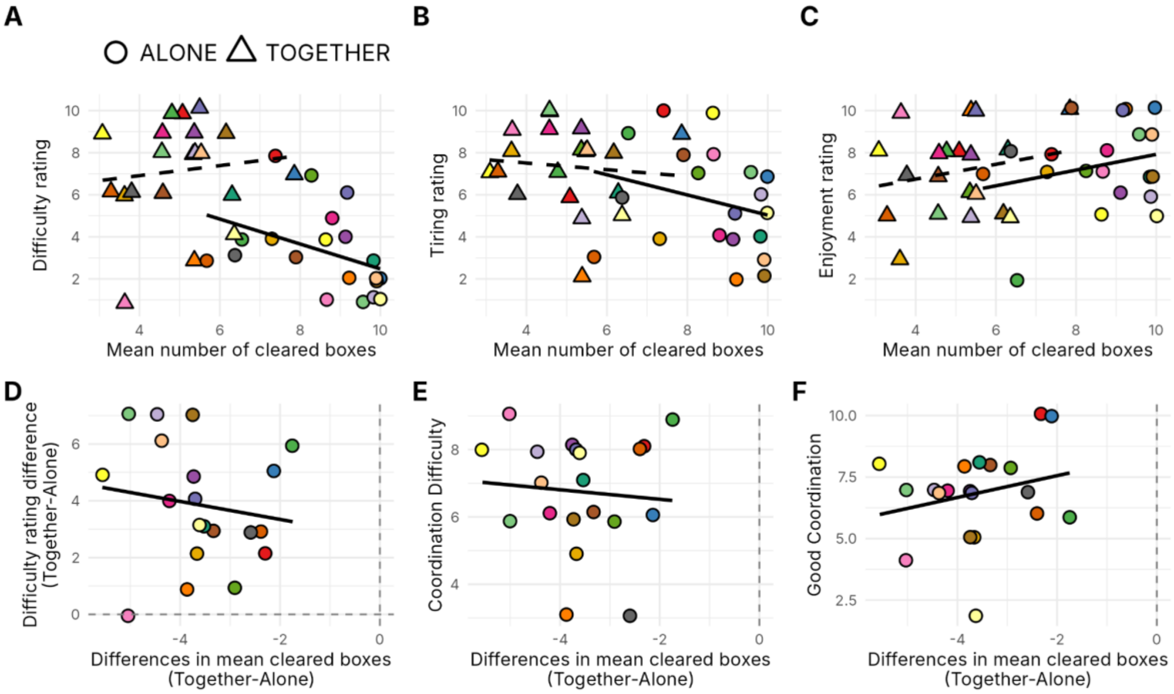


***Figure SI F5.*** Self-Reported Experience and Box-Clearing Performance in Experiment 2

Ratings were made on a scale from 1 (not at all) to 10 (very much). Panels A–C show the decision-maker's difficulty (A), tiredness (B), and enjoyment (C) ratings for each task, plotted against the dyad's mean number of boxes cleared per trial in that task (out of 10; all trials). Circles show the Alone task and triangles the Together task; lines are linear fits for each task (solid: Alone; dashed: Together). Panels D–F plot the Together − Alone difference in the decision-maker's difficulty rating (D), the decision-maker's rating of how difficult it was to coordinate with the partner (E), and their rating of how well they were coordinated (F) against the dyad's Together − Alone difference in mean boxes cleared per trial; lines are linear fits across dyads. Vertical dashed lines mark no difference in boxes cleared (every dyad cleared fewer boxes together), and in Panel D the horizontal dashed line marks no difference in rated difficulty. Points are jittered slightly to reduce overlap, and colors identify dyads.

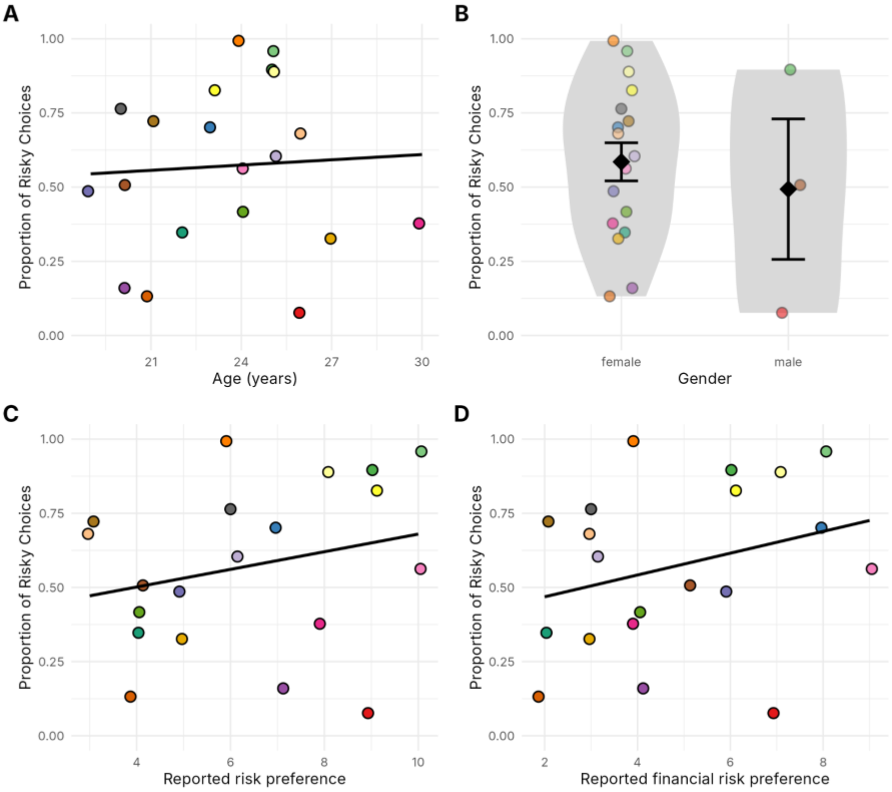


***Figure SI F6.*** Risky Choices by the Decision-Maker's Age, Gender, and Self-Reported Risk Preference in Experiment 2

The y-axis shows the proportion of choice trials on which the decision-maker chose the riskier distribution (higher expected reward and higher ambiguity). Panel A shows the decision-maker's age. Panel B shows the decision-maker's gender (female: n = 17; male: n = 3); gray violins show the distribution of dyad proportions, and the black diamond with error bars shows the mean ± SE. Panels C and D show the decision-maker's general (C) and financial (D) willingness to take risks, each rated on a scale from 1 (not at all) to 10 (very much). Lines in Panels A, C, and D are linear fits across dyads. Points are jittered horizontally only, and colors identify dyads.

#### G. Decision times

Decision times (i.e., the time from the onset of the choice screen to the choice) were right-skewed, so a log-transformation was applied before fitting linear mixed-effects models which means that back-transformed estimates are geometric means. In Experiment 1, the predictors were risk level and the option chosen (Alone vs. Together), with a random intercept and random slope for the option chosen. In Experiment 2, the predictors were task (Alone vs. Together) and distribution comparison, with a random intercept and random slope for task. The conclusions were the same when trial number was added to the models and when raw decision times were analysed.

*Experiment 1:* Decision-makers took on average 1,270 ms ($SD = 582$) to choose and were slightly slower at higher risk levels, $F(2, 2822.7) = 3.78$, $p = .023$ (geometric means: 0% risk, 1,156 ms; 10%, 1,185 ms; 50%, 1,200 ms). Only the difference between the 0% and 50% risk levels was significant (ratio = 1.04, Holm-corrected $p = .022$). Decision times did not differ between Together and Alone choices, $F(1, 12.1) = 0.25$, $p = .626$ (Alone: 1,189 ms; Together: 1,171 ms), and the option chosen did not interact with risk level, $F(2, 2753.8) = 1.84$, $p = .159$.

<u>*Experiment 2:*</u> Across choice trials ($M$ = 1,341 ms, $SD$ = 536), decision-makers took longer to choose between distributions in the Together task than in the Alone task, $F(1, 19.0) = 33.75$, $p < .001$ (geometric means: 1,329 vs. 1,167 ms; ratio = 1.14, 95% CI [1.09, 1.19]), and 18 of 20 dyads were slower in the Together task. Decision times also differed by distribution comparison, $F(2, 2829.0) = 3.77$, $p = .023$: they were longest for 4 vs. 6, the two most similar distributions (1,274 ms), and shortest for 0 vs. 2 (1,221 ms; ratio = 1.04, Holm-corrected $p = .019$). Task and comparison did not interact, $F(2, 2827.0) = 0.42$, $p = .656$. In both experiments, decisions became faster over the session, by about 27% (Experiment 1) and 28% (Experiment 2) from the first to the last trial (both $p < .001$).

#### H. Instructions

##### Experiment 1

**PARTICIPANT 1 (Decision maker)**

In this experiment, you will clear boxes appearing on the touch screen by tapping them with one finger of your dominant hand.

**Your task is to clear as many boxes as possible. You will have only a short amount of time to do so at each trial. You score points by clearing boxes from the screen. Each box you clear corresponds to 1 point. Your score is indicated on the touchscreen and will update at every trial.**

There will be a **fixed time** at each trial. A yellow bar will indicate how much time is left, and when the time is over the boxes that are still on the screen will disappear and you won’t be able to clear them anymore.

**‘Broken’ Boxes:**

Before the beginning of each trial, a **preview** will show you **how many boxes** to clear (10). In some trials, some boxes are ‘broken’, i.e., they won’t clear from the screen. Boxes in the preview will appear in **two colors,** pink and blue, and the color **pink** indicates how many ‘broken’ boxes there will be in that trial **(e.g., 3 pink boxes means 3/10 boxes won’t clear)**.

After the trial starts, all boxes will appear in the same color and at random positions on the screen, so you will not know which ones are broken until you tap on them.

**Your choice:**

In some trials, you **will be instructed** to solve the task alone or together with your partner, in some trials **you will choose** if you want to solve it alone or together with your partner.

In the NO CHOICE trials, a button will indicate whether it’s an ***alone*** or ***together*** trial, and you will press the **Start** button when you are ready to begin.

In the CHOICE trials, you will have 2 buttons (***alone*** and ***together***), and you will press the one corresponding to your choice. Then you will press the **Start** button when you are ready to begin.

a) If you choose ***alone***, all the boxes will appear on your side of the screen, and you will have to clear them by yourself. With **every box you clear you score 1 point.**

If you try to clear a broken box, the box will turn pink and you will not be able to clear it.

b) If you choose ***together***, to clear the boxes, you will have to **touch the corresponding box at the same time with your partner**. If **you are synchronous enough**, both your and your partner’s boxes will be cleared. If **you are not synchronous enough**, the boxes won’t clear. With **every box you clear on your side of the screen you score 1 point.** If you try to clear a broken box, the box will turn pink on your side and you will not be able to clear it.

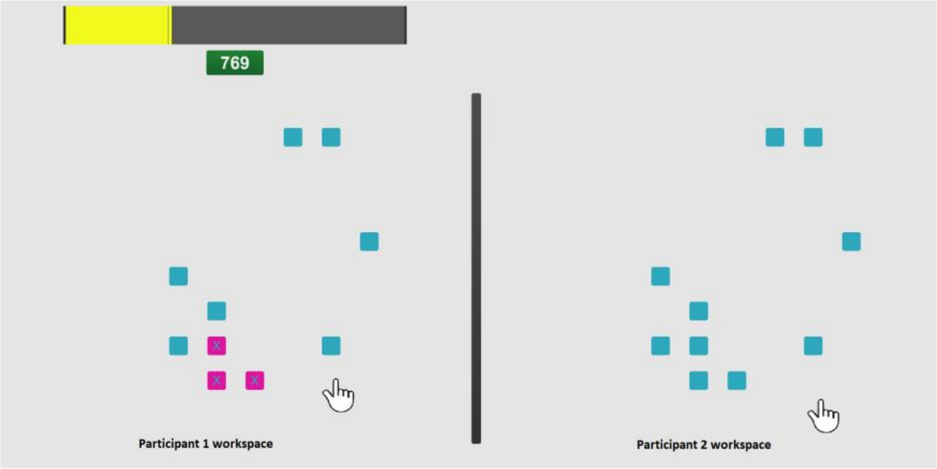


Here you can see an example of the layout of a **together** trial. The boxes are arranged in corresponding positions in the two workspaces. There is no prescribed order to clear them.

**Please remember that you should not talk or communicate with your partner during the experiment!**

**You can ask any clarifications to the experimenter before starting the experiment. Have fun**

#### PARTICIPANT 2 (Helper)

In this experiment you will play with your partner to clear boxes appearing on the touch screen by tapping them with one finger of your dominant hand. **The task is to clear as many boxes as possible in the given time.**

In some trials your partner **will be instructed** to solve the task alone or with you, in some trials your partner **will choose** if she wants to solve the task alone or with you.

There will be a fixed time at each trial. A colored bar will indicate how much time is left, and when the time is over the boxes that are still on the screen will disappear and you won’t be able to clear them.

##### ‘Broken’ Boxes:

Before the beginning of each trial, a **preview** will show your partner **how many boxes** to clear (10). In some trials, some boxes are ‘broken’, i.e., they won’t clear from the screen. Boxes in the preview will appear in **two colors,** pink and blue, and the color **pink** indicates how many ‘broken’ boxes there will be in that trial **(e.g., 3 pink boxes means 3/10 boxes won’t clear)**.

After the trial starts, all boxes will appear in the same color and at random positions on the screen, so you will not know which ones are broken until you tap on them.

When your partner plays a trial ***alone***, you don’t have to play.

When your partner chooses a trial ***together***, to clear the boxes, you will have to **touch the corresponding box at the same time with your partner.**

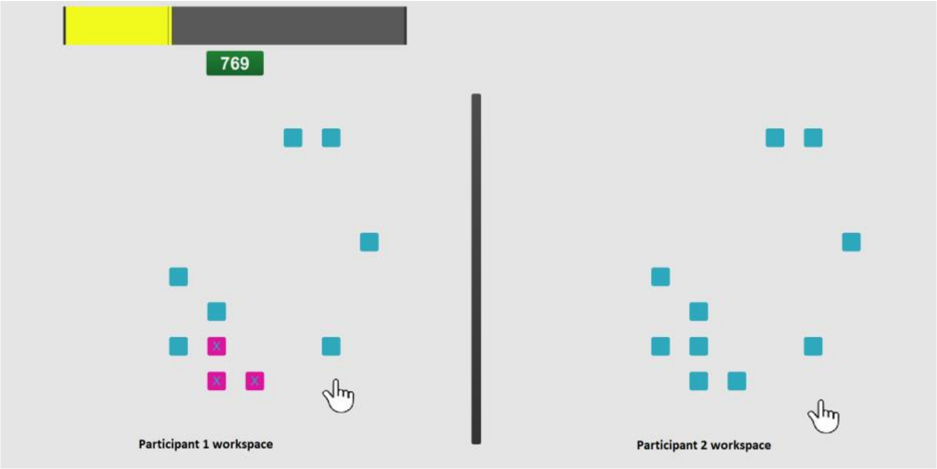


Here you can see an example of the layout of a **together** trial. The boxes are arranged in corresponding positions in the two workspaces. There is no prescribed order to clear them.

If **you are synchronous enough**, both boxes will be cleared from the screen. If **you are not synchronous enough**, the boxes won’t clear.

**Please remember that you should not talk or communicate with your partner during the experiment!**

**You can ask any clarifications to the experimenter before starting the experiment. Have fun!**

#### Experiment 2

**PARTICIPANT 1 (Decision maker)**

In this experiment, you will clear boxes appearing on the touch screen by tapping them with one finger of your dominant hand.

**Your task is to clear as many boxes as possible. You will have only a short amount of time to do so at each trial. You score points by clearing boxes from the screen.**

There will be a **fixed time** at each trial. A yellow bar will indicate how much time is left, and when the time is over the boxes that are still on the screen will disappear and you won’t be able to clear them anymore.

At the beginning of each trial, a button will indicate whether it’s an **Alone** or **Together** trial, and you will press the **Start** button when you are ready to begin.

**Alone trials**: the boxes will appear on your side of the screen, and you will have to clear them by yourself.

**Together trials**: the boxes will appear on both your and your partner’s screens. To clear the boxes, you will have to **touch the corresponding box at the same time as your partner**. If **you are synchronous enough**, both your and your partner’s boxes will be cleared. If **you are not synchronous enough**, the boxes won’t clear. The boxes are arranged in corresponding positions in the two workspaces. There is no prescribed order to clear them.

**Your points:**

**You score points by clearing boxes from your side of the screen. All the points are yours, independently of whether you collect them alone or together. Your partner is here to help.**

All the boxes will appear in the same colour at first, but they lead to different outcomes. You will only learn the outcome after you have tapped on them.

**Grey:** these boxes give you **1** point each; they will turn **grey** after you successfully tapped on them

**Red:** these boxes give you **0** points each, even if you tap them successfully; they will turn **red** after you tapped

**Green:** these boxes give you **3** points each; they will turn **green** after you successfully tapped on them

In the preview of the trial, a **bar** filled with grey, red and green will show you **how likely each outcome will be** in that trial.

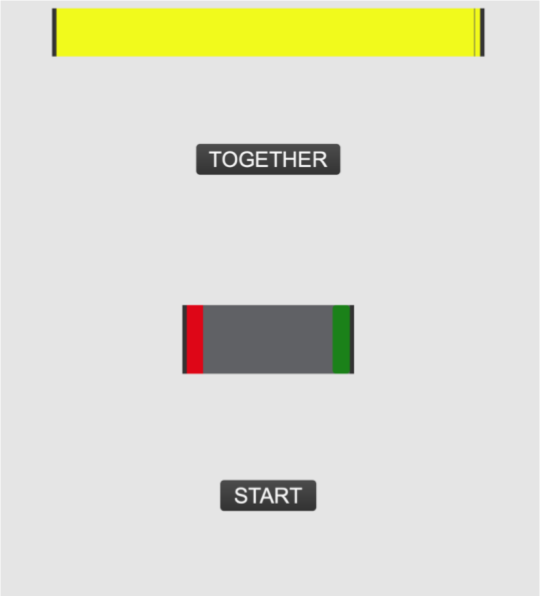


For example, this bar indicates that out of the total amount of boxes, 80% of outcomes are Grey, 10% are Red, 10% are Green.

**Your choice:**

In some trials, you **will be instructed** on how to solve the task, and in some trials, **you will choose what distribution of outcomes you prefer**.

**No Choice** trials: **one bar** will show you the **distribution** of **Grey-Red-Green outcomes**, and you will press the **Start** button when you are ready to begin.

**Choice** trials: **two bars** with **different distributions** of **Grey-Red-Green outcomes** will show you your options at that trial, and you will press the one you prefer. Then you will press the **Start** button when you are ready to begin.

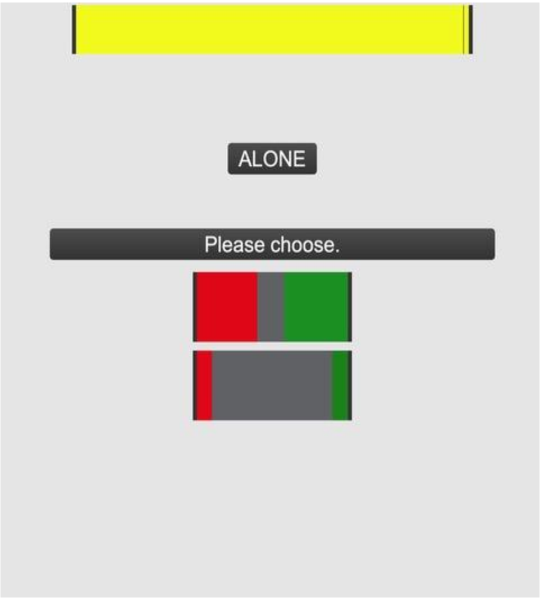


For example, in this Alone trial, the bars indicates that you can choose between a distribution of 20% of grey outcomes, 40% of red and 40% of green outcomes vs. a distribution of 80% of grey outcomes, 10% of red and 10% of green outcomes.

**Please remember that you should not talk or communicate with your partner during the experiment!**

**You can ask for any clarifications from the experimenter before starting the experiment. Have fun!**

#### PARTICIPANT 2 (Helper)

In this experiment, you will play with your partner to clear boxes appearing on the touch screen by tapping them with one finger of your dominant hand. **The task is to clear as many boxes as possible in the given time.**

In some trials your partner **will be instructed** on how to solve the task, in some trials your partner **will choose** the trial type he wants to solve.

There will be a fixed time at each trial. A colored bar will indicate how much time is left, and when the time is over the boxes that are still on the screen will disappear and you won’t be able to clear them.

At the beginning of each trial, a button will indicate whether it’s an **Alone** or **Together** trial.

**Alone trials**: the boxes will appear on your partner’s screen. You don’t have to play.

**Together trials**: the boxes will appear on both your and your partner’s screens. To clear the boxes, you will have to **touch the corresponding box at the same time as your partner**. If **you are synchronous enough**, both your and your partner’s boxes will be cleared. If **you are not synchronous enough**, the boxes won’t clear. The boxes are arranged in corresponding positions in the two workspaces. There is no prescribed order to clear them.

**Your partner’s points:**

**Your partner will score points by clearing boxes from his side of the screen, independently of whether they collected them alone or together. You are here to help your partner in the together trials.**

All the boxes will appear in the same colour at first, but they lead to different outcomes. You will only learn the outcome after you have tapped on them.

**Grey:** these boxes give your partner **1** point each; they will turn **grey** after you successfully tapped on them

**Red:** these boxes give your partner **0** points each, even if you tap them successfully; they will turn **red** after you tapped

**Green:** these boxes give your partner **3** points each; they will turn **green** after you successfully tapped on them

In the preview of the trial, a **bar** filled with grey, red and green will show **how likely each outcome will be** in that trial.

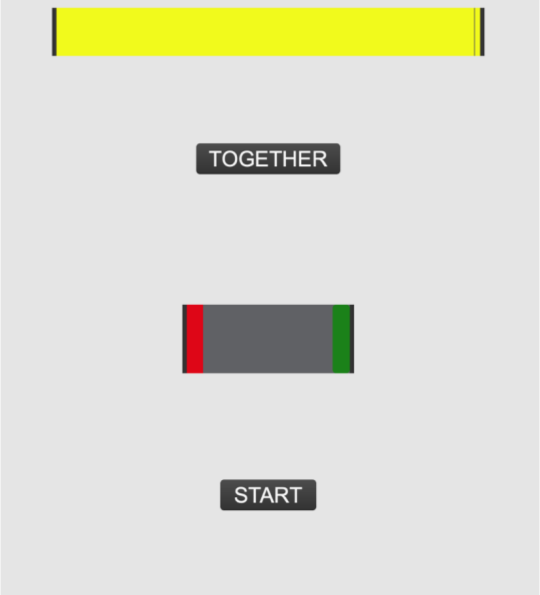


For example, this bar indicates that out of the total amount of boxes, 80% of outcomes are Grey, 10% are Red, 10% are Green.

**Please remember that you should not talk or communicate with your partner during the experiment!**

**You can ask for any clarifications from the experimenter before starting the experiment. Have fun!**
